# The Lsm1-7 complex is stable *in vivo* and preferentially affects transcripts in relation with their sequence length

**DOI:** 10.64898/2026.12.12.773498

**Authors:** Laurence Decourty, Abdelkader Namane, Guilhem Janbon, Cosmin Saveanu

## Abstract

Like-SM (Lsm) proteins form conserved heptameric complexes in eukaryotes, with distinct roles in RNA metabolism. The nuclear Lsm2-8 complex facilitates spliceosomal U6 snRNA maturation and function, whereas the cytoplasmic Lsm1-7/Pat1 complex affects mRNA translation and degradation. A proposed role for Lsm1-7 is to recruit the decapping machinery to unstable mRNA that are rapidly deadenylated. However, the requirement for deadenylation in RNA decapping has been challenged by recent studies. To investigate the ability of budding yeast Lsm1-7 to recruit the decapping enzyme Dcp2, we used affinity purification combined with stable isotope labeling with amino acids in cell culture (SILAC) for Lsm1 and Dcp1. These experiments confirmed known partners and revealed an unexpected association of Lsm1 with the mitochondrial large ribosomal subunit, consistent with recent large-scale proteomic data. Metabolic labeling demonstrated the *in vivo* stability of the Lsm1-7 complex. It also showed that the association with Dcp2 is highly dynamic, suggesting that a recruitment of decapping complexes, if possible, is very transient. To evaluate the role of Lsm1 in mRNA degradation, and its relationship with decapping, we used an inducible degron system to deplete Lsm1 or Dcp2. While temporary depletion of Dcp2 led to an increase in the levels of short-lived transcripts, as expected, Lsm1 depletion did not. Instead, mRNAs level changes after Lsm1 depletion were inversely correlated with transcript length and, implicitly, their propensity to form phase-separated condensates. Our results demonstrate that Lsm1-7 is a remarkably stable complex *in vivo* that selectively affects the mRNA levels of specific transcripts. Together with prior work, these results suggest that the Lsm1-7 complex maintains and restricts specific mRNA pools rather than acting as a general mRNA degradation factor.

## Introduction

Exonucleolytic degradation of messenger RNA in eukaryotes is blocked by the 5’ end cap structure and by the 3’ end poly(A) tail (Furuichi *et al*, 1977; Bernstein *et al*, 1989). Early experiments using mRNA reporters found that faster deadenylation speeds correlated with mRNA instability in *Saccharomyces cerevisiae* (Muhlrad *et al*, 1994, 1995; Decker & Parker, 1993) and mammalian cells (Shyu *et al*, 1991; Ozgur *et al*, 2010). These observations led to the hypothesis that deadenylation must occur prior to decapping, a model that rapidly gained traction. For example, a pioneering study measured both decapping status and poly(A) tail length in mouse liver samples and hepatoma cells showed that decapped, but otherwise full length, mRNA species for several transcripts displayed shorter poly(A) tails than the ones of total mRNA population (Couttet *et al*, 1997). How deadenylation could be responsible for an accelerated decapping remained unclear. A potential mechanism emerged with the identification of links between Lsm proteins and decapping components (Fromont-Racine *et al*, 2000; Tharun *et al*, 2000) and the co-purification of oligoadenylated mRNA with components of the Lsm1-7/Pat1 complex (Tharun & Parker, 2001). Moreover, the absence of LSM1, for example, was correlated to stabilization of an MFA2-derived reporter mRNA (Bouveret *et al*, 2000; Boeck *et al*, 1998; Bonnerot *et al*, 2000). These results supported a model for RNA degradation initiation in yeast: for a rapidly degraded RNA, a fast poly(A) shortening leads to formation of oligoadenylated mRNA, which is recognized by the Lsm1-7/Pat1 complex. This complex then recruits the decapping complex (Dcp2/Dcp1/Edc3) stimulating cap removal (reviewed in Passmore & Coller, 2021; He & Jacobson, 2022). The resulting monophosphorylated 5’ mRNA end is targeted by the Xrn1 exonuclease, leading to degradation of the body of the RNA (Hsu & Stevens, 1993). In support of this model, Lsm1-7/Pat1 was shown to bind to oligo(A) RNA *in vivo* (Tharun & Parker, 2001) and *in vitro* (Chowdhury *et al*, 2014, 2007), even if the *S. pombe* Lsm1-7/Pat1 complex shows preference for 3’ end oligouridylated RNA *in vitro* (Montemayor *et al*, 2020). Reconstitution, co-purification and two-hybrid studies further demonstrated that Pat1 modulates the RNA binding of the Lsm1-7 complex and provides a physical bridge between this complex and the decapping enzyme Dcp2 (Nissan *et al*, 2010; Lobel *et al*, 2019; Pilkington & Parker, 2008).

In addition to an impact on mRNA degradation, Lsm1-7/Pat1 complexes are also involved in translation regulation (reviewed in Marnef & Standart, 2010; Vindry *et al*, 2019). For example, depletion of Pat1 from cellular extracts inhibits the formation of translation initiation complexes on a capped and polyadenylated mRNA (Wyers *et al*, 2000). Indirect evidence of a translation role of Lsm complexes comes from the observation that strains with defective Lsm genes show growth defects that are accentuated by the absence of ribosomal protein genes RPL37A or RPL9A (Decourty *et al*, 2021). Moreover, LSM1 function is required for the efficient translation in yeast of an mRNA of the plant Brome mosaic virus (Jungfleisch *et al*, 2015). Translation effects of the Lsm1-7 complex are not restricted to yeast since both PATL1 (human equivalent of yeast Pat1, also called Pat1b) and GIGYF2, a translation initiation repressor, are associated with human Lsm1 (Totaro *et al*, 2011). How translation regulation effects of Lsm1-7/Pat1 are linked with mRNA degradation or ribosome quality control (Ferrand *et al*, 2026) remains unclear.

A prevalent mRNA degradation model depends on the proposed role of Lsm1-7 to bind oligoadenylated mRNA and subsequently to activate decapping on the bound RNA. These roles are historically linked with the discovery of Lsm proteins and of their role in RNA metabolism. “Like-Sm”, Lsm, proteins have, similar to spliceosomal Sm proteins, a conserved “Sm” domain widely present in eukaryotes, archaea and bacteria (Séraphin, 1995). The Sm domain was initially named after the reactivity of specific spliceosomal proteins with anti-Sm antibodies isolated from the serum of a patient (Stephanie Smith) suffering from systemic lupus erythematosus. These antibodies played a major role in the discovery of spliceosomal components and splicing (reviewed in Reeves *et al*, 2003). Sm proteins associate in heptameric complexes that form on spliceosomal RNAs U1, U2, U4 and U5. In *S. cerevisiae*, Lsm1-7 and Lsm2-8 share a core of six proteins (Lsm2, 3, 6, 5, 7, 4) but differ in their seventh subunit (Lsm1 vs. Lsm8) (Bouveret *et al*, 2000; Sharif & Conti, 2013; Novotny *et al*, 2012). Lsm2-8 is nuclear and participates to the stability and function of the U6 spliceosomal RNA, the only snRNA whose gene is transcribed by the RNA polymerase III (reviewed in Didychuk *et al*, 2018). In addition to Lsm1-7 and Lsm2-8, other complexes containing Lsm proteins were described. For example, a hybrid complex containing several Sm proteins and Lsm10 and Lsm11 participate to human histone pre-mRNA 3’-end processing (Sun *et al*, 2020).

Multimeric rings of Sm-type proteins that bind RNA are not restricted to eukaryotes. In bacteria, the best-known member of the Sm protein superfamily is Hfq, which was extensively studied for its role as a chaperone of regulatory small RNAs in *E. coli*, but can also function to trigger RNA degradation (reviewed in dos Santos *et al*, 2019; Vogel & Luisi, 2011). The formation of a homohexamer of Hfq indicates that multimerization is probably a feature of all small Lsm proteins. Archaea follow a similar pattern, as most organisms present between 1 and 3 Lsm proteins encoded in their genome (Payá *et al*, 2023). Multimers of the Sm-like protein SmAP1 associate with *Pyrococcus furiosus* mRNA that contain U-rich motifs towards their 3’ ends (Reichelt *et al*, 2023) Thus, Lsm-type proteins are widely involved in RNA-related processes in all domains of life.

Despite the elegance of the model that links deadenylation speed with decapping through Lsm1-7-dependent activation of Dcp2, its *in vivo* relevance, particularly for rapidly degraded mRNAs, is unclear. Several observations challenge it. First, estimation of poly(A) length on a large scale in yeast and other species led to the observation that longer tails correspond to more unstable transcripts (Lima *et al*, 2017), which was unexpected. Moreover, when mRNAs were destabilized by depletion of poly(A) binding protein in mammalian cells, instability was found associated with an increase in the size of their poly(A) tail (Kajjo *et al*, 2022). Measurements performed on decapped degradation intermediates in *S. pombe* revealed the unexpected presence of long poly(A) tracts (Rissland & Norbury, 2009), further suggesting that decapping occurs independent of deadenylation. Second, large-scale measurements of the impact of Lsm1-7/Pat1 defects on mRNA levels and half-life, revealed that these factors affect a relatively small number of specific transcripts (He *et al*, 2018). Moreover, decapping itself as the limiting factor for RNA degradation might be restricted to a few transcripts that represent only a fraction of the mammalian transcriptome (Luo *et al*, 2021, 2020). Third, both large-scale and reporter-based experiments showed that a temporary block of deadenylation is not followed by a change in mRNA degradation rates for rapidly degraded RNAs. However, blocking decapping had a stabilizing effect on the studied transcripts (Audebert *et al*, 2024). If the Lsm1-7/Pat1 have no impact on nonsense-mediated mRNA decay (NMD), a pathway that does not require deadenylation to activate decapping (Muhlrad & Parker, 1994), Lsm proteins are enriched within NMD RNA-protein complexes (Dehecq *et al*, 2018). Similar to the interaction with the decapping factor Dcp2 (Tharun & Parker, 2001), the association with NMD factors of the Lsm1-7/Pat1 complex depends on the presence of RNA (Dehecq *et al*, 2018). Thus, Lsm1-7/Pat1 are RNA binding factors that are present in RNA protein complexes together with Dcp2 and NMD proteins, in an association that might depend on an RNA scaffold. Finally, initial observations of a protective effect of Lsm1-7/Pat1 from 3’ to 5’ degradation of transcripts in yeast (He & Parker, 2001) were also found for autophagy gene mRNAs both in yeast and mammalian cells (Gatica *et al*, 2019a, 2019b). Recent results obtained with the filamentous fungal plant pathogen *Fusarium graminearum* also indicate a protective effect of Lsm1-7 binding to specific mRNA (Ren *et al*, 2026). Thus, contradictory biochemical and functional results suggest that the mechanisms by which the Lsm1-7 complex affects the stability or translation of mRNA in *S. cerevisiae* and other species is not well understood.

In this work we investigated two features of the deadenylation-dependent mRNA degradation model: the ability of the Lsm1-7 complex to recruit Dcp2 and the link between Lsm1-7 function and mRNA degradation. To investigate Lsm1-7/Pat1 and its potential in recruiting Dcp2, we used metabolic labeling of nascent polypeptides followed by affinity purification and protein quantification in the fractions associated with Lsm1 and Dcp1. Our data revealed the high *in vivo* stability of the Lsm1-7 heptamer and Dcp1-Dcp2 interactions, but also the highly dynamic Lsm1-Dcp2 interaction that is not easy to fit in a recruitment scenario for mRNA degradation. To investigate on a large scale the impact of Lsm1 on RNA levels, we used degron strains for rapid depletion of Lsm1 and Dcp2. This way, we avoided some of the shortcomings of comparing mRNA levels of a wild type strain with yeast strains lacking either *LSM1* or *DCP2*, which are slow growing and can be subject to compensatory mutations (Kim & van Hoof, 2020). Lsm1 depletion led to increased levels for several known mRNA targets, with results that were well correlated with previously published data sets. Instead of the expected correlation with RNA stability or average poly(A) length, predicted by the prevalent model of Lsm1-7 function in mRNA decay, we identified a strong correlation of Lsm1 depletion effects with transcript coding sequence size. This new feature of the Lsm1-affected transcripts is mirrored by protein level changes in the absence of *LSM1*, as recently measured by label-free mass spectrometry (Messner *et al*, 2023). Our results suggest that Lsm1-7/Pat1 complexes do not directly mediate RNA decapping but rather function in connection with translation regulation and propensity to form phase-separated condensates, with downstream effects on mRNA stability. Thus, further efforts will be needed to identify the specific mRNA bound by Lsm1-7/Pat1 complexes and to elucidate how these associations depend on, or affect mRNA translation and stability.

## Results

### Metabolic labeling measures a highly dynamic association between Lsm1-7 and Dcp2

Given the well-established interaction between Lsm1-7 and decapping components, we sought to estimate their *in vivo* dynamics. Specifically, we were interested in the strength of the Lsm1–Dcp2 association, as it represents a critical molecular link in the deadenylation-dependent mRNA degradation model. We took advantage of the recent description of strategies that investigated the dynamics of multi-protein complexes through metabolic labeling of newly synthesized proteins in combination with affinity purification. Such methods were employed, for example, to measure the affinities, order of association and formation of subcomplexes of the nuclear pore (Hakhverdyan *et al*, 2021; Onischenko *et al*, 2020). This approach is particularly effective in distinguishing, for example, recently synthesized proteins by their association with ribosomal particle precursors, when the tagged protein is only transiently part of the studied complex (unpublished observation).

To test the association and exchange of Dcp2 and Lsm1, we combined a short heavy lysine labeling of newly synthesized proteins with affinity purification of Lsm1-TAP (**Fig. 1A**). As a control for this pulse SILAC/affinity purification experiment, we included a Dcp1-TAP strain, as Dcp1 is a direct binding partner of Dcp2 in yeast (She *et al*, 2006). We chose isotopically labeled lysine (L-Lysine-^13^C_6_,^15^N_2_) for the experiment, since arginine, another common SILAC amino acid, can be partially converted to proline (Bicho *et al*, 2010), complicating data analysis. Additionally, prototrophic yeast strains downregulate lysine synthesis in the presence of exogenous lysine, ensuring efficient incorporation of isotopically labeled amino acids in proteins (Fröhlich *et al*, 2013). Labeling of nascent proteins with heavy amino acids is a powerful tool that allowed large-scale estimations of protein half-life in yeast (Christiano *et al*, 2014). Given the median protein half-life of 8.8 hours, global protein turnover during our 30 minutes labeling period should be minimal.

**Figure 1.**
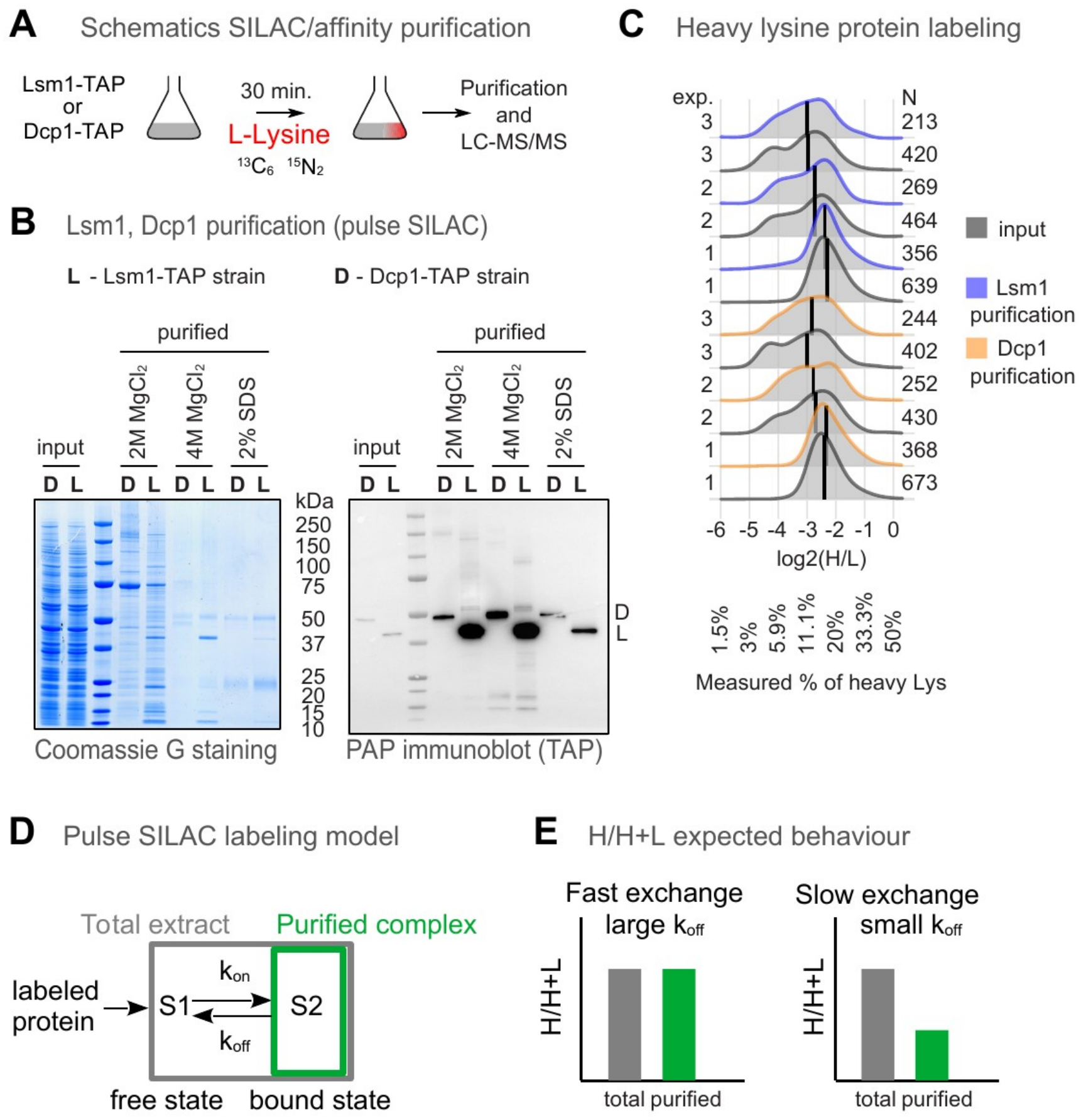
Experimental setup for estimating the dynamics of Lsm1 and Dcp1 associated complexes. **A.** Schematics of the metabolic labeling experiment, in which Dcp1-TAP and Lsm1-TAP strains were grown for 30 minutes in the presence of heavy (H) lysine, prior to the purification of the associated complexes, trypsin digestion and quantitative mass spectrometry. **B.** Efficient purification of both tagged protein was estimated by immunoblot against the purification tag (right) and Coomassie staining of the successive eluates obtained with 2M and 4M MgCl_2_, fractions used for mass spectrometry. Each lane corresponds to approximately 1/5000 of input and 1/10 of purified sample. **C.** Global labeling levels were comparable between total extracts and purified samples, as estimated from the percentage of heavy lysine signal, with a median labeling between 10 and 20% (indicated by the black bars). Each curve represents the distribution of measured heavy lysine percentages in both total extracts (gray lines) and purified samples (colored lines). The scale used corresponds to a log2 transformation of (H/L) values - the corresponding percentage of heavy lysine is also indicated. N indicates the number of quantified proteins in each sample. **D.** Simple model for protein labeling and flow from synthesis to a free state and to a bound state (adapted from Onischenko *et al*, 2020). **E.** Expected relative labeling for a protein that rapidly exchanges between S1 and S2 (left), or is stably bound to S2 (right).

We first validated the efficient purification of both Lsm1 and Dcp1 TAP-tagged proteins by immunoblotting. Both tagged factors were highly enriched in the purified fractions, as illustrated by the strong increase in the tagged protein signal, despite the marked reduction in the amount of protein signal in the purifications, as estimated by Coomassie Blue staining (**Fig. 1B**). Next, we used mass spectrometry of trypsin-digested samples to quantify heavy lysine incorporation in the input and purified samples. The average incorporation of heavy lysine was 13.3% (**Fig. 1C**), closely matching the expected percentage of “new” protein produced over a period of 30 minutes for the strains used in the experiment. Assuming a doubling time of 1.5 hours, under exponential growth, the mass of cells increases by 20.6% in 30 minutes, which is an upper limit to the maximum observable labeling levels. We were not able to estimate the specific labeling of Dcp2 in the total extract, but, since its reported half-life of 9.2 hours (Christiano *et al*, 2014) is close to the average half-life of yeast proteins, we used the average value as an approximation of labeling levels for both Dcp2 and other proteins lacking specific measurements.

Comparing protein labeling between purified fractions and total extracts provides insights into protein dynamics. Considering two states for the protein of interest, either free (S1) or bound to the purified complex (S2) (**Fig. 1D**), labeling patterns can be interpreted as follows: a) fast exchange between S1 and S2 leads to rapid equilibration of labeling, resulting in similar labeling levels in both the purified fraction and total extract (**Fig. 1E**); b) slow dissociation from the complex results in lower labeling levels in the purified fraction. These interpretations are consistent with mathematical modeling of labeling from previous work (Onischenko *et al*, 2020).

To evaluate labeling percentage for co-purified proteins, we first identified factors that were strongly enriched in the isolated fractions. To calculate relative enrichment, one must measure signal intensity for proteins in both total extracts and purified fractions. However, these paired measurements were not available for all analyzed proteins due to the complexity of the total extract, precluding accurate measurements for all proteins. To be able to compute enrichment for all the proteins identified in the purified fractions, we used known protein abundance values in yerast (Ho *et al*, 2018). Abundance values were well correlated with signal intensity in total extracts (**Fig. S1**) and used to compute relative enrichment, as previously described (Dehecq *et al*, 2018). Among the enriched proteins, we identified, as a positive control, the two tagged proteins and partners that are shared between the two complexes, such as Dcp2, Pat1, the other Lsm proteins, Dhh1 and Upf1 (**Fig. 2A, B**). Their enrichment levels were different, likely to depend on the distribution of the tagged proteins in different sub-complexes. Thus, for example, while Pby1 had a strong signal in association with Dcp1, its enrichment in the Lsm1 associated complex was moderate. Also, while the enrichment of Lsm1 partners, such as Lsm2, Lsm4 or Lsm5 was close to the value observed for Lsm1, it was lower in the Dcp1 fraction.

**Figure 2.**
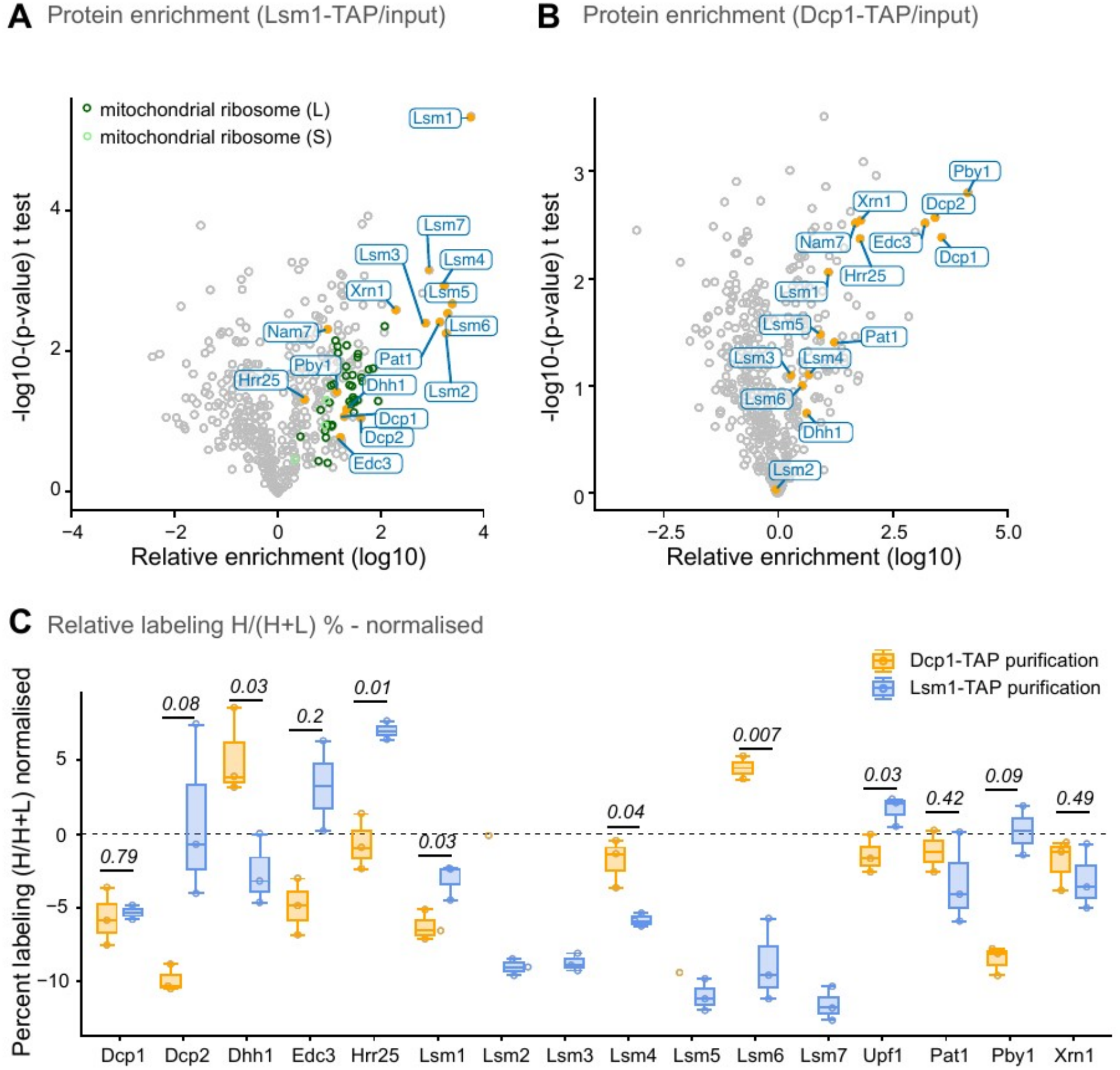
Differences in heavy lysine labeling in purified complexes distinguish fast and slow exchange partners for Dcp1 and Lsm1. **A.** Volcano plots for identified protein partners of Lsm1 or Dcp1 (**B**). Relative enrichment was computed by comparison with total protein levels. **C.** Percent of difference in labeling from the median of each sample were computed for proteins found enriched with Dcp1-TAP and Lsm1-TAP. Higher values indicate higher levels of labeling (fast exchange) while lower values indicate the enrichment of unlabeled protein (slow exchange). The indicated *p*-values correspond to two sample Welch *t-tests* comparing the results obtained with Dcp1 (orange) or Lsm1 (blue) for the hypothesis of no difference. The average labeling over all samples was 15.6%. Thus, a negative value of 7.8 points on the graph correspond to a relative decrease in labeling of 50%.

The obtained enrichment results were consistent with previous large-scale publications, including our own previous results for Dcp1 (**Supplemental Fig. S2, S3** and **Supplemental Table S1**). Unexpectedly, our Lsm1-TAP purification revealed specific association with mitochondrial large ribosomal subunit proteins, including Mrpl10, Mrpl3, and Mrpl22. While the functional significance of these interactions remains unclear, a recent large-scale proteomics study independently reported similar associations between Lsm complexes and the mitoribosome. Notably, this association was observed for Pat1 and several Lsm proteins (Lsm2, Lsm3, Lsm4, Lsm7) but not for the nuclear Lsm8 (Michaelis *et al*, 2023). Thus, it is possible that the Lsm1-7/Pat1 has an association with the large subunit of the mitochondrial ribosome in the particular conditions used for labeling (high concentration of cells in synthetic complete medium). Alternatively, co-purification with the large ribosomal subunit could also be artefactual and linked with the affinity of the Lsm1-7 complex to RNA. Altogether, this initial analysis confirmed the specificity and efficiency of purifications under the labeling conditions used.

Once we established a list of confirmed Lsm1 and Dcp1 interacting proteins, we computed how much their labeling with heavy lysine deviated from the expected values in the purified fraction and expressed this deviation as a percentage. A negative deviation of labeling value suggests a strong, stable association with the tagged protein, resulting in a higher proportion of “old” (pre-existing) protein, that was not exchanged with newly synthesized one during the labeling period (**Fig. 1D, E**). We observed very clearly this second behavior for all the Lsm proteins that could be reliably detected and measured in the Lsm1-TAP purification (**Fig. 2C** and **Supplemental Table S2**). Similarly, Dcp2 and Pby1 showed low “new protein” signal in the Dcp1-TAP purification and near-average labeling in the Lsm1-TAP purification. These results confirmed the stability of the Lsm1-7 ring and indicate a low dissociation rate for Dcp2 and Pby1 in association with Dcp1. They are consistent with the auto-association of Lsm proteins in the Lsm1-7 heteroheptameric ring (Zhou *et al*, 2014b) and with prior experiments showing the direct interactions of yeast Dcp1 with Dcp2 and Pby1 (Charenton *et al*, 2020). Interestingly, while Pat1 was highly enriched in Lsm1 purifications (**Fig. 2A**), its labeling levels remained close to the sample average (**Supplemental Table S2, Fig. 2C**). This result suggests rapid exchange between Lsm1-7 bound Pat1 and the free Pat1 pool. To examine the robustness of our labeling measurements done at protein level, we looked at individual Dcp2 peptide labeling values across the three independent replicates for both Dcp1 and Lsm1 purifications. Consistently lower labeling was measured for Dcp2 peptides in Dcp1 purifications compared to Lsm1 purifications, while similar levels of labeling were measured for Pat1 or Xrn1 (**Supplemental Fig. S4**).

Pulse-SILAC combined with affinity purification revealed stable Lsm1-7 and Dcp1-Dcp2 interactions *in vivo*, and measured a highly dynamic association between Lsm1 and Dcp2. This dynamic interaction is consistent with a transient presence of the decapping enzyme Dcp2 in proximity of Lsm1-7, required for decapping activation if Lsm1-7 binds short poly(A) mRNA. It is also compatible with the RNA-dependence of the interaction between Dcp2 and the Lsm1-7 complex previously described (Tharun & Parker, 2001). The dynamic exchange of Dcp2 in the Lsm1-bound fraction is also consistent with a transient role for the Lsm1-7 complex in Dcp2 complex formation or stability, independent of RNA binding. In either case, reduced Lsm1-7 function would be expected to result in decapping defects, potentially affecting either rapidly deadenylated mRNAs specifically or Dcp2-dependent degradation substrates more broadly.

### Lsm1 depletion has a minor impact restricted to specific mRNAs

Biochemical investigation of Dcp2-Lsm1 interaction from isotopic labeling, together with the previous reports of an RNA-dependent association of the Lsm1-7 complex with decapping factors (Tharun & Parker, 2001) prompted us to investigate the impact of Lsm1 on the decay of rapidly degraded mRNA. If, as the deadenylation-dependent model suggests, unstable mRNA are rapidly deadenylated and degraded through an Lsm1-dependent decapping activation, we expect to see changes in fast turnover mRNA levels when Lsm1 is depleted. We chose to test Lsm1 depletion rather than the conventional deletion of the *LSM1* gene, as the *lsm1*Δ strain exhibited severe growth defects in our hands. We took advantage of an inducible degron system (Audebert *et al*, 2024), in which *O. sativa TIR1* ubiquitin ligase is expressed under the control of a β-estradiol inducible promoter and Lsm1 is fused with an auxin inducible degron sequence. After building the *lsm1*-ideg (for inducible degron) strain, we validated the efficiency of induced target degradation by adding both β-estradiol and IAA (indole-3-acetic acid, auxin) to the cell culture. Total protein extracts were tested for the amount of tagged Lsm1 by immunoblotting. While the signal persisted at 10 minutes following the addition of the drugs, it was almost completely lost at 1 hour (**Fig. 3A**). At 2 and 4 hours following inducer addition both the signal for the tagged Dcp2 and tagged Lsm1 were almost undetectable (**Fig. 3B**). As long as protein degradation was not induced, the *lsm1*-ideg strain grew at speeds that were similar to wild type (**Fig. 3C**). Under degron inducing conditions, growth of the *lsm1*-ideg strain was impaired comparable with the the control strain that expresses only the TIR1 ubiquitin ligase (**Fig. 3D-F**).

**Figure 3.**
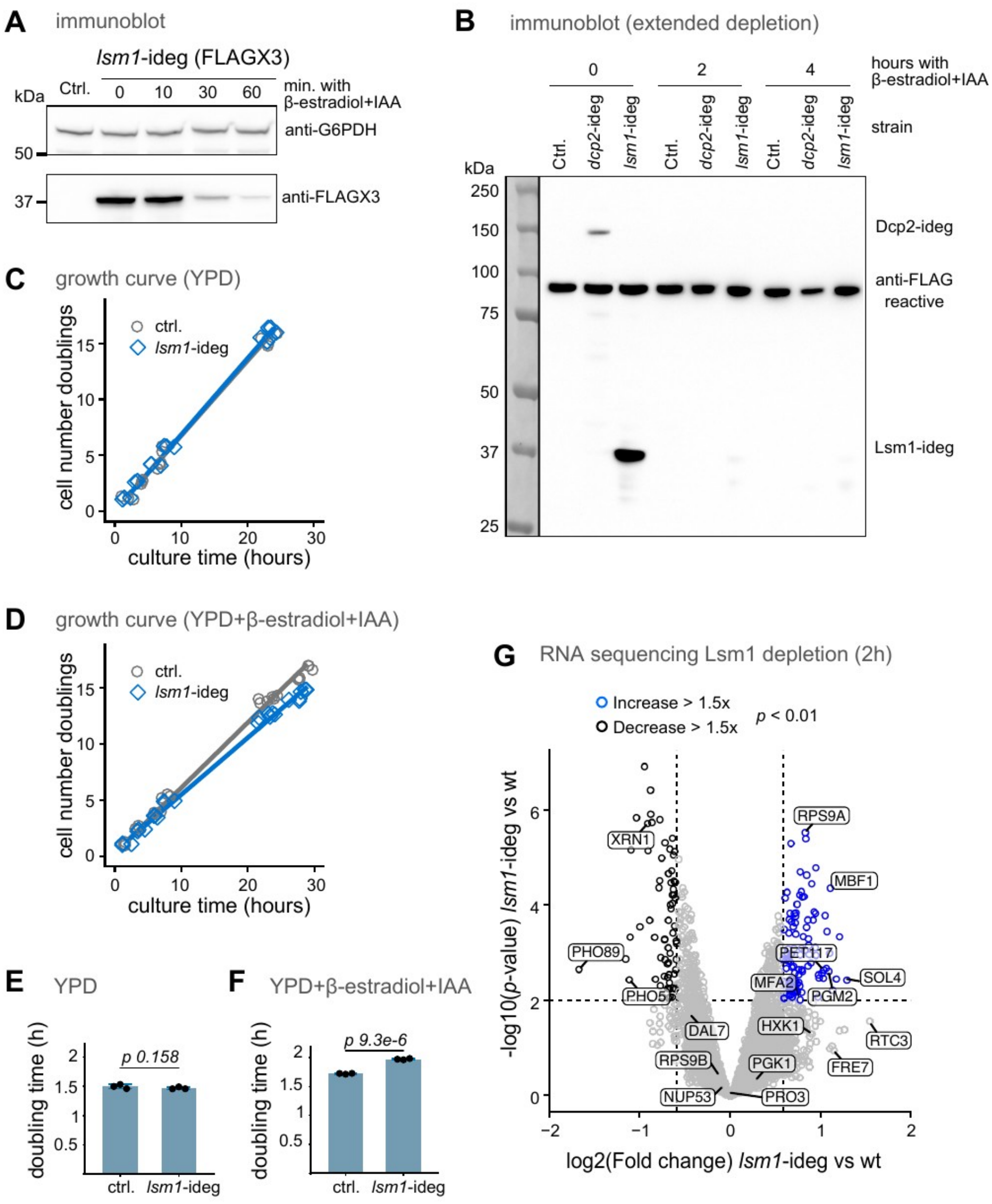
Rapid depletion of Lsm1 is followed by minimal changes in mRNA levels. **A.** Validation of an inducible Lms1 degron strain (*lsm1*-ideg) was done with immunoblotting of total protein extracts and detection of the tagged Lsm1 with anti-FLAG antibodies at different time points after induction of Lsm1-AID degradation with β-estradiol and IAA. Anti-Zwf1 (G6PDH) antibodies were used as a loading and transfer control. **B.** Similar to A, but including Dcp2 depletion and up to 4 hours of drug treatment. The strong band present in all lanes is specifically labeled by anti-FLAG antibodies in total yeast extracts and served as a loading control. **C.** Growth of wild type and *lsm1*-ideg strain in the absence, or presence **(D)** of degradation inducers. Average doubling times were similar in the absence of β-estradiol and IAA (**E**) and longer for the *lsm1*-ideg strain in their presence (**F**). Indicated *p*-values correspond to a two-sample Welch t-test. **G.** Volcano plot for changes of mRNA levels in *lsm1*-ideg cells treated for 2 hours with β-estradiol and IAA compared with wild-type cells treated identically. Transcripts showing a reproducible increase or decrease of more than 1.5 fold are highlighted in blue and black. Specific transcripts that are known to be affected by Lsm1 or were further tested are labeled.

The short depletion period inherent to the degron system presents a limitation: for highly stable mRNAs, even complete inhibition of degradation may result in only minor changes in total RNA levels. Consequently, rapid protein depletion assays are most sensitive to detecting changes in fast-turnover mRNAs. Given that rapidly degraded mRNAs are considered to be subject to fast deadenylation and decapping, the degron system is particularly well-suited for testing the hypothesis that Lsm1-7 is required for fast, deadenylation-dependent mRNA degradation. We thus undertook an RNA sequencing experiment in cells in which Lsm1 was depleted for 2 hours, using as a negative control a strain expressing inducible TIR1 alone and as a positive control the depletion of the decapping enzyme Dcp2, in the previously described *dcp2*-ideg strain (Audebert *et al*, 2024). Total RNA was extracted from samples collected 2 hours after drug addition and subjected to ribosomal RNA depletion (siPools) and stranded short-read Illumina sequencing (Novogene). The obtained normalized read counts are provided in **Supplemental Table S3**.

When compared with the negative control, Lsm1 depletion led to relatively modest changes in mRNA levels (**Fig. 3G**). Interestingly, the transcripts showing at least a 1.5 fold increase in the Lsm1 depleted sample were not globally found to be increased following the depletion of Dcp2 (**Fig. 4A**, blue dots), which was unexpected if Lsm1-7 acts through decapping activation. Moreover, the correlation between changes of RNA levels in the two conditions was very low to inexistent (**Supplemental Fig. S5A**), even if they affected transcripts that were previously classified according to their sensitivity to *DCP2* or *LSM1* deletion (He *et al*, 2018). For instance, we analyzed changes in the levels of RTC3 mRNA, a transcript known to accumulate in *pat1*Δ, *lsm1*Δ, and *dhh1*Δ strains. While Lsm1 depletion had less pronounced global effects than Dcp2 depletion, we observed an increase in RTC3 mRNA levels after 2 hours of treatment with IAA and β-estradiol in both cases (**Supplemental Fig. S5B**). Other validated transcripts from He et al., such as those for *BUR6* and *LSM3* (with a reported increase in half life from 6 to 27 minutes in the previous study), were shown to be affected only by *LSM1* but not by *DCP2*. In the case of Lsm1 and Dcp2 depletion, no or very minor changes in these transcript levels were observed. A transcript affected by *DCP2* and *PAT1* absence, such as *HXK1*, was increased following Dcp2 and Lsm1 depletion. Finally, transcripts that were decreased in the experiments using *DCP2* deletion strains in the previous publication, were also clearly decreased following Dcp2 depletion in our experiments (e.g. *TMA19*). Altogether, these results showed that the changes in the levels of affected transcripts were relatively well correlated with the ones measured two hours after Lsm1 or Dcp2 depletion in a degron system. We also observed differences from the deletion strain results. For example, despite the increase in half-life for *DIF1* mRNA from 8 to 23 minutes in the absence of *LSM1* (He *et al*, 2018), the increase in the *DIF1* mRNA levels after 2 hours of Lsm1 depletion was not obvious (**Supplemental Fig. S5B**). These individual discrepancies can be explained by the limited depletion time used in our case, as compared with gene deletion in the previous publications.

**Figure 4.**
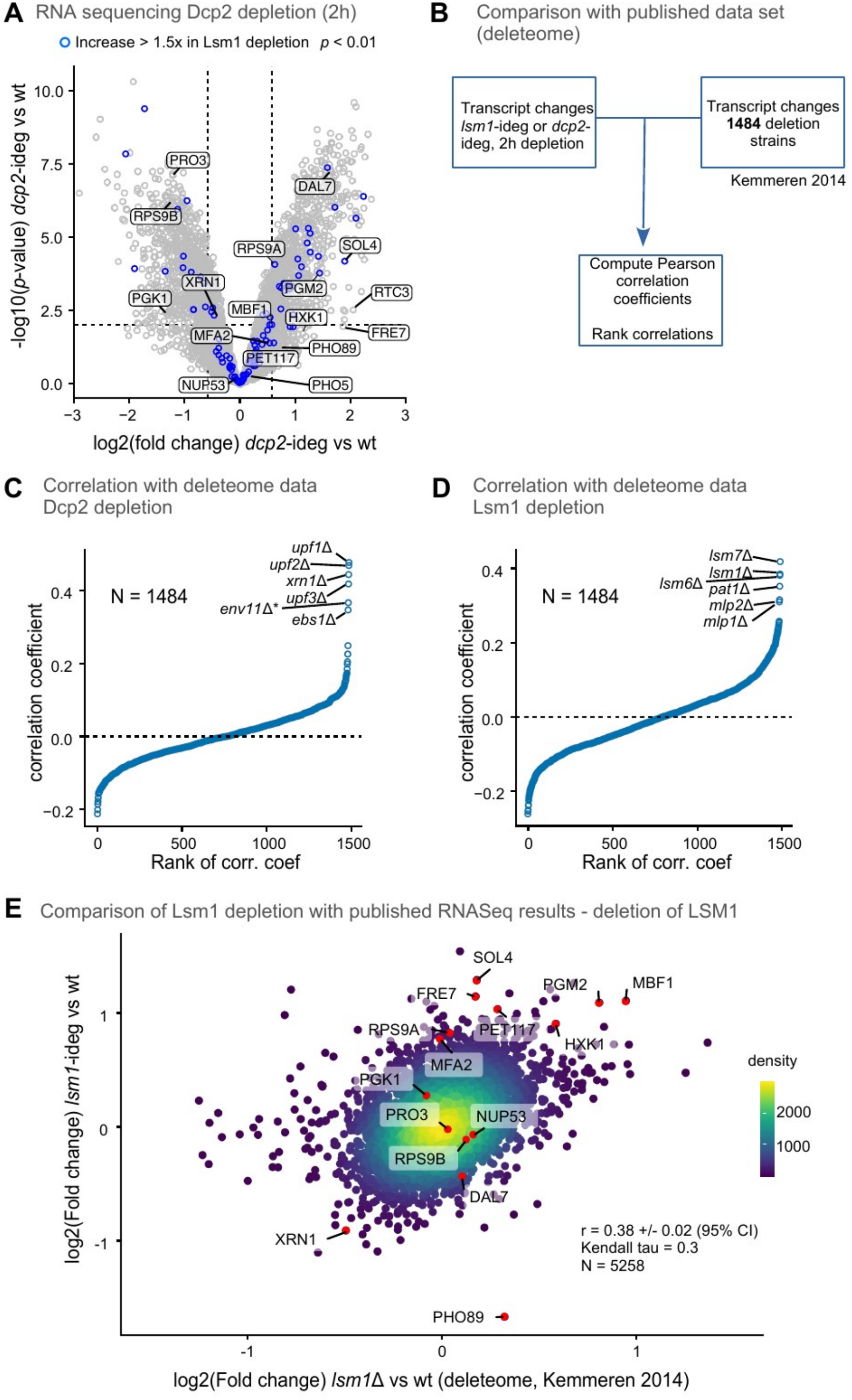
Lsm1 depletion affects specific transcripts that are robust across published data. **A.** Volcano plot for changes of mRNA levels in *dcp2*-ideg cells treated for 2 hours with β-estradiol and IAA compared with control cells treated identically. Transcripts showing an increase following Lsm1 depletion ar indicated in blue. Specific transcripts that are known to be affected by Lsm1 or were further tested are labeled (as in Fig. 3G). **B.** Strategy for comparing the Lsm1 and Dcp2 depletion RNA Seq results with previous results obtained on a large scale with deletion mutant strains (Kemmeren *et al*, 2014). Correlations were ranked to identify mutants that show a transcriptome change profile close to the one measured at 2 hours of protein depletion for Dcp2 (**C**) and Lsm1 (**D**). **E.** Correlated changes between deletion of *lsm1* (Kemmeren *et al*, 2014) and Lsm1 depletion (y axis), with labels for transcripts that are highlighted in Fig. 3G and 4A.

To further investigate our results in the context of large scale data we compared them with the systematic analysis of mRNA changes in 1484 yeast deletion strains (Kemmeren *et al*, 2014), as illustrated in **Fig. 4B**. For Dcp2 depletion, our RNA sequencing results were best correlated with mutants lacking NMD, including *upf1*Δ, *upf2*Δ and *upf3*Δ or the absence of the exonuclease Xrn1 (**Fig. 4C**). This result is compatible with the major role played by the decapping enzyme during yeast NMD, potentially through direct recruitment by Upf1 (reviewed in Ruiz-Gutierrez *et al*, 2026). Once decapped, NMD substrates are degraded by Xrn1, explaining the observed correlation. For Lsm1 depletion, our results were best correlated with the RNA level changes observed in strains lacking *lsm7*, *lsm1*, *lsm6* and *pat1* (**Fig. 4D**). An illustration of the correlation between RNA changes observed in an *lsm1*Δ strain and following 2 hours of Lsm1 depletion is presented in **Fig. 4E**. Since our results were correlated with those obtained by deleting *PAT1*, we also performed comparisons with other recently reported RNA sequencing data obtained in mutants affecting these complexes (Vijjamarri *et al*, 2023). We observed, as expected, a correlation between Lsm1 depletion and *pat1*Δ effect (**Supplemental Fig. S6A**), but no global correlation with the deletion of the gene for the RNA helicase *DHH1* (**Supplemental Fig. S6B**). Finally, we took advantage of a recent large-scale analysis of protein level changes in yeast mutants (Messner *et al*, 2023) to show that the mRNA changes observed following 2 hours of Lsm1 depletion were correlated with changes in protein levels observed in a strain lacking *LSM1*, but not with the changes observed in the absence of *DCP2* (**Supplemental Fig. S7A, B**). These multiple comparisons and correlations suggest that perturbation of Lsm1-7/Pat1 function has a robust impact on specific transcripts that is reflected in protein level changes, even if the range of observed variation is limited.

Once we established that the obtained results were robust, we looked for potential functional links among the affected transcripts. Gene ontology (GO) term enrichment was evaluated using *gProfiler* (Raudvere *et al*, 2019) with a list of mRNA most increased following Lsm1 depletion. Only a few GO terms showed enrichment, several of them in relation with mitochondria and one in relation with glucose-6-phosphate metabolism (**Fig. 5A**). In this latter case, the transcripts with increased levels correspond to three proteins that are involved in the initial steps of glucose-6-phosphate metabolism: *GLK1* for glucose phosphorylation, *PGM2* for the transformation of glucose-1-phosphate to glucose-6-phosphate and *SOL4* for the transformation of 6-phosphogluconolactone to 6-phosphogluconate in the pentose phosphate pathway. The increase in the levels of SOL2 and PGM2 RNA were tested by RT-qPCR, confirming the RNA sequencing results (**Fig. 5B**). We also validated the changes in transcripts for mitochondrial proteins CYC1 and PET117, but could not detect a robust increase in the levels of FRE3, a transcript coding for a protein involved in iron metabolism (**Fig. 5C**). In addition to these validations, we also analyzed the variations in the levels of transcripts that were previously identified as affected by Lsm1, MBF1 and RTC3 (**Fig. 5D**). Interestingly, we confirmed that different versions of the same ribosomal protein gene, RPS9, behaved differently following Dcp2 or Lsm1 depletion. RPS9B levels were decreased following Dcp2 depletion, while RPS9A levels were not affected. Lsm1 depletion slightly increased the levels of RPS9A, with no impact on RPS9B (**Fig. 5D**).

**Figure 5.**
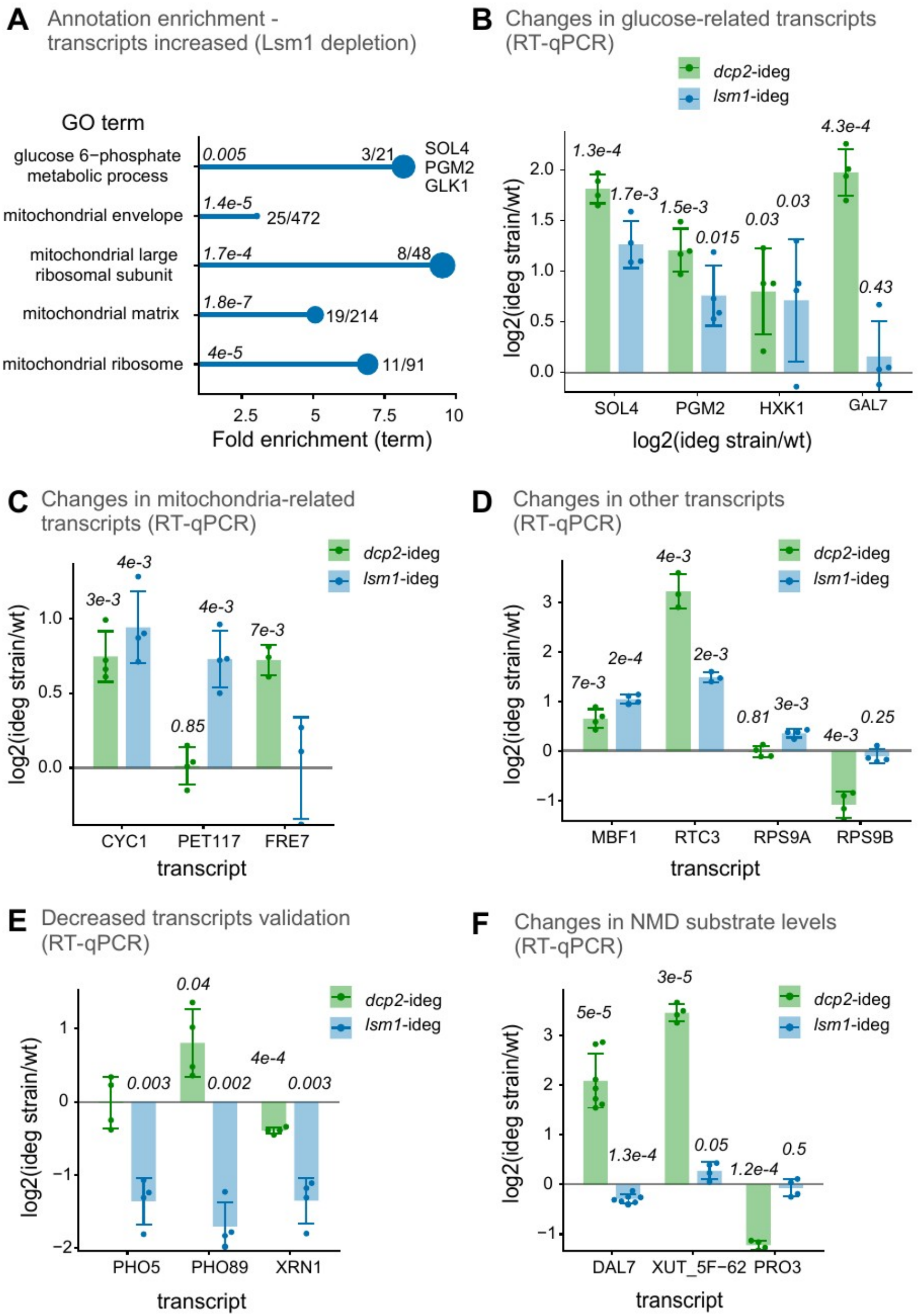
Lsm1 depletion affects transcripts linked with glucose metabolism and mitochondria. **A.** GO-term analysis using *gProfiler* (Raudvere *et al*, 2019) for 111 transcripts with increased levels following Lsm1 depletion identified annotations over-represented in this class. Adjusted *p-values*, number of genes in the increased class and number of genes annotated to the term are indicated. **B to F.** Results of quantitative analysis of transcript level changes following depletion of Dcp2 or Lsm1 using RT-qPCR compared to control. The reference transcript used for normalization of RNA amounts was NUP53. Indicated *p-values* correspond to one-sample *t-test* values for the hypothesis of no difference from 0 (no change).

In addition to the transcripts showing increased levels in our conditions, we also validated the specific decrease in the levels of two transcripts for genes involved in phosphate metabolism, PHO5 and PHO89, and of the transcript coding for the exonuclease Xrn1 (**Fig. 5E**). The case of the XRN1 mRNA is particularly interesting as a decrease in the levels of the Xrn1 protein was reported in the absence of Lsm1 (Messner *et al*, 2023). This result is particularly interesting as it implies that some of the observed impact of Lsm1 depletion or gene deletion on mRNA levels could be secondary to a rapid decrease in the levels of the Xrn1 exonuclease.

Since some results obtained by RNA sequencing in preliminary experiments suggested a potential impact of Lsm1 depletion on NMD substrates, we tested DAL7 and XUT_5F-62 by RT-qPCR. While both these transcripts showed 4 to 8 fold increase in the Dcp2 depleted strain, they were not affected by Lsm1 depletion (**Fig. 5F**). A transcript that we have used previously to normalize mRNA levels tested by RT-qPCR, PRO3, was not affected by Lsm1 but showed reduced levels when Dcp2 was depleted. For comparisons, we thus normalized all the presented results using the signal of NUP53, a transcript that showed no change in any of the conditions analyzed by RNA sequencing.

### RNA changes following Lsm1 depletion are inversely correlated with transcript length

Once we validated individual transcripts and found that our results were correlated with previous data in deletion mutant strains, we wondered what features of the transcripts could explain the observed changes. The first obvious test was to see whether the transcripts increased in the absence of Lsm1 correspond to short-lived mRNA as predicted by the current models about Lsm1 function. We thus recovered half-life mRNA results from a previous publication that used metabolic labeling to assess mRNA stability (Miller *et al*, 2011). and that is well correlated with independent measurements of half-life (Baudrimont *et al*, 2017). A comparison with Lsm1 depletion results (**Fig. 6A**) and Dcp2 depletion results (**Fig. 6B**) led to surprising results. In the case of Dcp2, as expected, a negative correlation was measured, which can be explained by the fact that more unstable transcripts have lower steady state levels that can rapidly increase when the RNA are stabilized (Audebert *et al*, 2024). On the contrary, Lsm1 depletion did not follow this trend, but instead showed a weak positive correlation between mRNA stability and the impact of Lsm1 depletion on transcript levels. These observations suggest that the Lsm1-7 complex is not involved in the rapid degradation of unstable transcripts, as previously thought.

**Figure 6.**
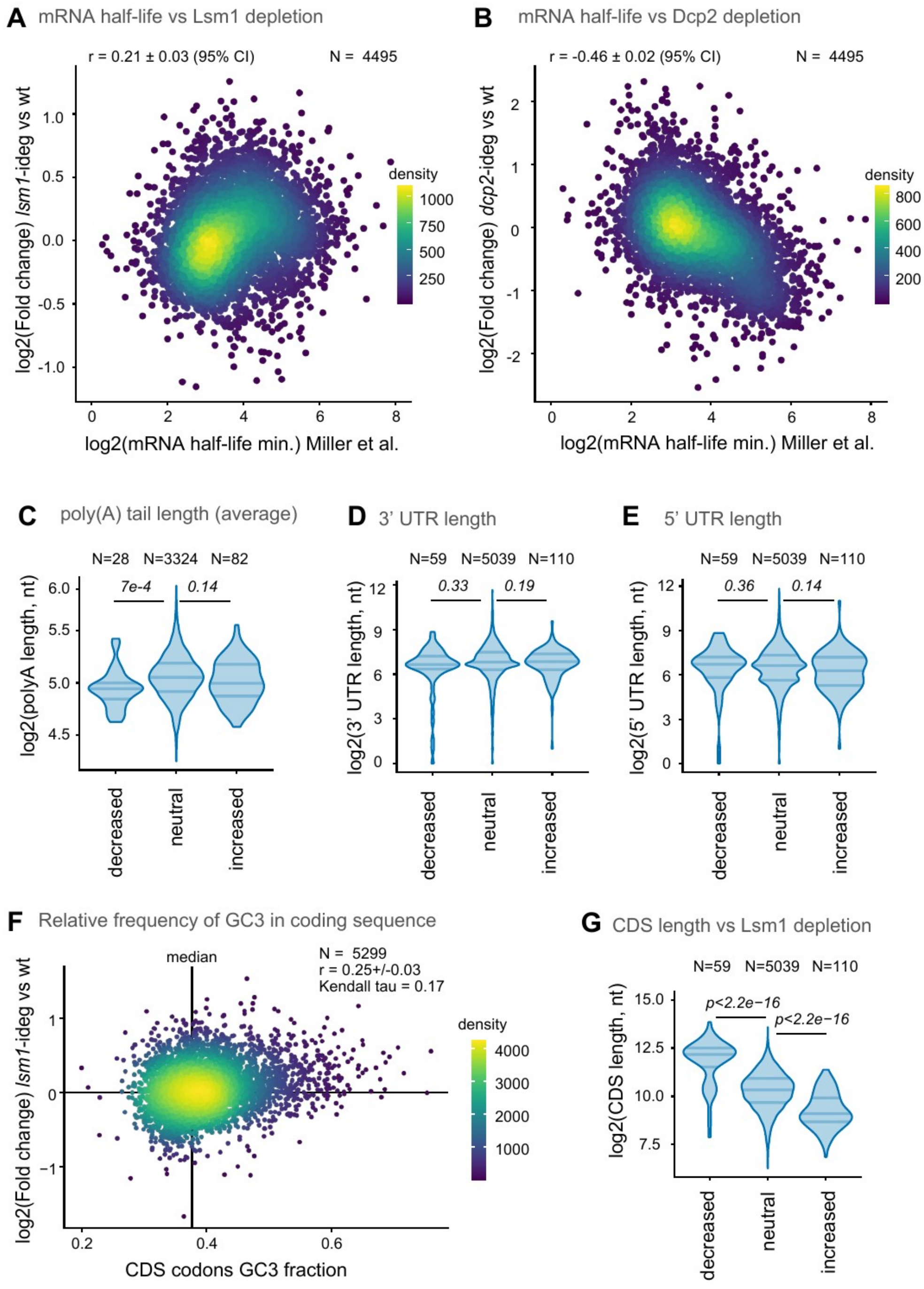
Transcript features and level changes following Lsm1 depletion. **A.** Comparison between changes in mRNA levels following depletion of Lsm1 and their reported half-life (Miller *et al*, 2011). The indicated statistics correspond to Pearson correlation for the log2 transformed values. **B.** Similar plot for the transcripts affected by Dcp2 depletion. Violin plots for differences between increased, neutral and decreased transcripts in the *lsm1*-ideg strain in terms of average poly(A) tail length (Subtelny *et al*, 2014) **(C)** annotated 3’ UTR length **(D)** and 5’ UTR length **(E)**, (annotations from Malabat *et al*, 2015). **F.** Comparison between percentage of G or C in the third position of codons for coding sequences (GC3) and mRNA changes following Lsm1 depletion. **G.** Difference between the average coding sequence length for transcripts with different changes following Lsm1 depletion (decreased, neutral or increase). The indicated *p-values* correspond to Kolmogorov-Smirnov non-parametric tests for equality of distributions, as implemented in R.

Since mRNA stability could not explain the impact of Lsm1 on transcript levels, we investigated other properties of the affected RNA. To this end, we selected increased, neutral and decreased transcripts and looked for potential effects of poly(A) tail, 3’ UTR length or 5’ UTR length. None of these measures were different among the three categories of transcripts (**Fig. 6C-E**). We thus investigated the importance of GC content in the coding sequence and observed a weak positive correlation between Lsm1 depletion effects and GC content, with a somewhat higher correlation with GC content at the third position of codons, noted GC3 (**Fig. 6F**). This initial observation was confirmed when testing other features of the coding regions, such as codon bias and frequency of codons as a function of the codon stabilization coefficient (Presnyak *et al*, 2015). Transcripts with increased levels following Lsm1 depletion showed better codon usage, as judged from codon bias comparison (**Supplemental Fig. S8A**) and a positive correlation with the codon stabilization coefficients, as computed on the first 33 (**Supplemental Fig. S8B**) or last 33 codons (**Supplemental Fig. S8C**), to avoid the contribution of coding sequence length to the results. Finally, we tested the potential link between coding sequence length and mRNA level changes and we were surprised to find a dual effect. We identified a length-dependent pattern: transcripts that increased in abundance following Lsm1 depletion tended to have shorter coding sequences, while those that decreased in abundance typically had longer coding sequences compared to transcripts showing no change (**Fig. 6G**). This intriguing observation was confirmed by the direct comparison between coding sequence length and fold change of transcripts (**Fig. 7A**). Thus, transcripts whose level increase in the absence of Lsm1 have a good coding potential and short length, while the reverse is true for transcripts whose levels decrease.

**Figure 7.**
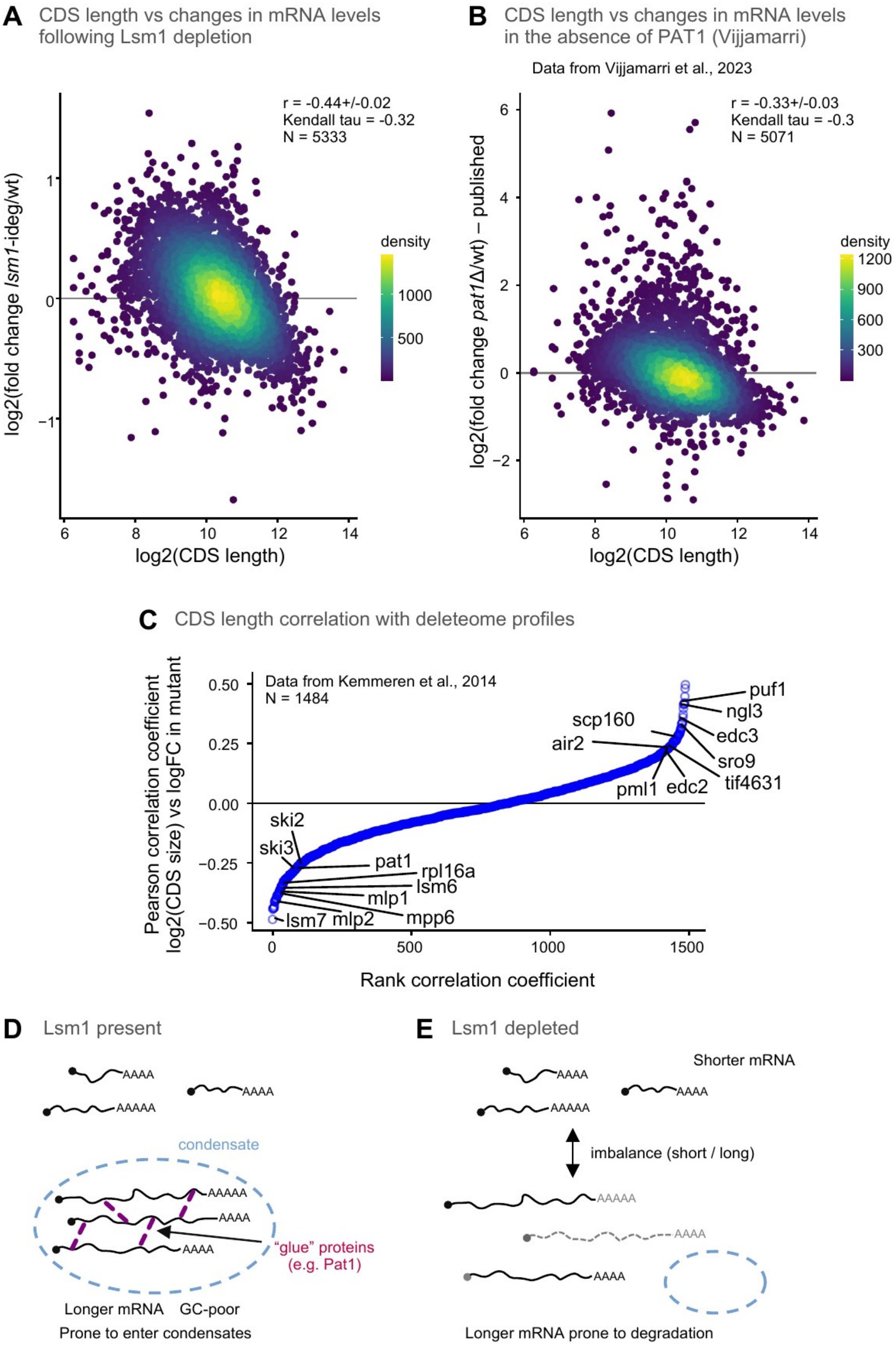
Coding sequence length correlates with Lsm1-7/Pat1 effects. **A.** Comparison between coding sequence length and observed changes in the levels of mRNA following Lsm1 depletion. **B.** Similar comparison done with the previously published analysis of the impact of PAT1 deletion (Vijjamarri *et al*, 2023). In both cases, Pearson correlation coefficients with their 95% confidence interval and non-parametric Kendall test “tau” values are indicated. **C.** A global analysis of the correlation between CDS length and impact on mRNA levels using the deleteome data (Kemmeren *et al*, 2014) was represented in increasing rank from the lowest, negative correlation coefficient, to the highest, positive correlation one. RNA-related genes are indicated. **D.** Potential explanation for the impact of Lsm1 depletion on mRNA level changes linked with RNA length. Lsm1 presence ensures normal levels of Pat1, that can act as a glue for the formation of RNA condensates, more efficient for relatively long mRNA. Shorter mRNA are excluded from these condensates. **E.** In the absence of Lsm1, Pat1 decreased levels release previously protected mRNA from condensates leading to an imbalance in the amounts of mRNA, correlated with RNA length.

Surprisingly, the link between transcript size and Lsm1 sensitivity was not limited to our data set. When testing published results (Vijjamarri *et al*, 2023) we observed a weaker, but obvious inverse correlation between coding sequence length and the impact of *PAT1* deletion (**Fig. 7B**). To extend this observation, we computed the correlation between coding sequence length and the results of the systematic deletion study published previously (Kemmeren *et al*, 2014). Strikingly, the strain showing the strongest negative correlation between mRNA level changes and coding sequence length was the one lacking *LSM7* (**Fig. 7C**). Other strains affecting the Lsm1-7/Pat1 complex were also among the ones showing this behavior, suggesting that transcript size is an important determinant of Lsm1-7 action. On the opposite side of these correlations, we observed that the deletion of several RNA translation or degradation genes such as *PUF1*, *EDC3 or TIF6431* was weakly correlated with coding sequence length, although the underlying mechanism remains unknown.

It was unclear why longer transcripts would decrease in abundance and shorter ones would increase following Lsm1 depletion. Since translation has a major impact on mRNA degradation in yeast (Presnyak *et al*, 2015; Parker & Jacobson, 1990; Herrick *et al*, 1990), we looked at differences in translation of long and short mRNA in relation with Lsm1 depletion effects. Pat1 was described to be involved in translation initiation inhibition (Wyers *et al*, 2000). We thus investigated the possibility that the observed length dependence was related with translation initiation rates. Among translation modulators, 4E-BPs are proteins that bind the cap binding factor eIF4E to block the formation of the translation initiation complex and regulate translation (for a review, Baskarapantula *et al*, 2025). Two 4E-BPs have been described in yeast, Caf20 and Eap1 and their preferential binding to mRNA has been tested by co-purification and RNA analysis (Costello *et al*, 2015). We found that the effect of Lsm1 depletion on mRNA was not correlated with eIF4E, Pab1, eIF4G1 or eIF4G2 binding but was weakly inversely correlated with their propensity to bind Eap1, and to a lesser extent Caf20 (**Supplemental Fig. S9, A to F**). Thus, mRNAs bound by a translation inhibitor decrease in levels in the absence of Lsm1 while those not likely to be bound increase in levels, a conclusion that is in agreement with the codon bias differences that we observed (**Supplemental Fig. S8**). We conclude that Lsm1 exerts a positive effect on mRNAs that are long and poorly translated and has a negative impact on short, highly translated mRNA. It is unclear if the two effects are related to a protective or degradative mechanism affecting mRNAs of different length and translated to different levels.

## Discussion

The Lsm1-7 complex has long been regarded as the critical link between rapid deadenylation and decapping initiation in eukaryotic mRNA degradation (for reviews, Dowdle & Lykke-Andersen, 2025; Vindry *et al*, 2019; Wilusz & Wilusz, 2013). However, this canonical model faces growing challenges. Large-scale analyses of poly(A) tail length distributions and mRNA degradation patterns reveal fundamental inconsistencies with deadenylation-dependent decapping (Lima *et al*, 2017; Audebert *et al*, 2024). These findings align with earlier observations in fission yeast, where decapped mRNA degradation intermediates surprisingly retained long poly(A) tails rather than the predicted oligoadenylated state (Rissland & Norbury, 2009). Collectively, these data suggest that decapping frequently occurs independently of prior deadenylation, particularly for rapidly degraded mRNAs. While evidence against the original deadenylation-dependent model continues to accumulate (e.g. specific Lsm1 targets identification, He *et al*, 2018), definitive validation requires rigorous experimental testing. Our results, obtained through an independent experimental approach, corroborate these emerging challenges to the canonical model. Rather than producing global effects, Lsm1 depletion affects only a subgroup of transcripts (reviewed in He & Jacobson, 2022). This targeted impact suggests a more nuanced role for the Lsm1-7/Pat1 complex in mRNA degradation than previously appreciated.

Our metabolic labeling measurements of a high mobility of the Dcp2 fraction bound to Lsm1 (**Fig. 2C**) reinforce previous observations that the Lsm1-7 ring and the decapping complex interact through an RNA scaffold ((Tharun & Parker, 2001)). This is radically different, for example, from the situation encountered during NMD, where Ufp1-Dcp2 interactions do not depend on RNA (Dehecq *et al*, 2018) and where Dcp2 is likely to be recruited by Upf1 on target mRNA. Thus, it seems unlikely that the Lsm1-7 complex is able to recruit Dcp2 on mRNA for their degradation. Our conclusion is at odds with the previously described interactions of Pat1, considered as a scaffold protein, which physically associates with the Lsm1-7 ring, Dcp2 and Xrn1 (Charenton *et al*, 2017). A possible explanation for this discrepancy is that the interactions between Pat1 and the Lsm1-7 ring are independent and do not occur at the same time as the interactions with Dcp2 or Xrn1. Partial complexes can be reconstituted between regions of Dcp2 and Pat1 and regions of Pat1 and Lsm1-7 (Lobel *et al*, 2019), but a complex that contains all these factors together has not been described yet.

In addition to the dynamic association of Dcp2 to Lsm1, our affinity purification and mass spectrometry experiments identified the enrichment of several components of the large subunit of the mitochondrial ribosome in association with Lsm1-TAP (**Fig. 2A, Supplemental Table S1**). This result is correlated with altered mitochondrial function observed in a mutant strain of *C. albicans* lacking both LSM1 allelles (Zhu *et al*, 2026). It is also correlated with GO term enrichment analysis of our RNA sequencing results (**Fig. 5A, C**), suggesting that mitochondrial function can be, directly or indirectly, affected by Lsm1-7.

RNA level changes following Lsm1 and Dcp2 depletion were not correlated (see, for example **Fig. 4A**), which was surprising. We thus looked into published results on mRNA degradation perturbation. The effects of the depletion of Not1, a major component of the Ccr4/Not deadenylase and Xrn1, the exonuclease that rapidly degrades decapped mRNA were investigated (Chappleboim *et al*, 2022). Interestingly, the authors observed a correlation between changes in half-lives when Not1 was depleted and changes when Xrn1 was depleted that was interpreted as evidence in support of the deadenylation-dependent mRNA decay model. However, in light of our present and previously published results, this correlation could also result from the intrinsic sensitivity of some transcripts to degradation from both 5’ and 3’ extremities. Some transcripts may be more sensitive to decapping, while others might be mainly degraded through a 3’ to 5’ pathway initiated by deadenylation, as our previous work has suggested (Audebert *et al*, 2024). To explore this further, we looked at individual transcripts that are affected by Lsm1, either in the original study of the gene deletion strain (He *et al*, 2018) or in our results with two hours depletion of the protein. For example, the stability of the *RTC3* mRNA, whose levels increased following Dcp2 and Lsm1 depletion (**Fig. 3G, 4A, 5D**) was not affected by deadenylation inhibition in a Not1 depletion experiment (Chappleboim *et al*, 2022). However, the *HXK1* transcript, increased following Dcp2 depletion in our data set (**Supplemental Fig. S5A, B**) and following *DCP2* deletion (He *et al*, 2018), was also found to have an increased stability upon Not1 depletion. These transcript-specific patterns of sensitivity to RNA degradation factors suggest that mRNA degradation pathways may be more nuanced than previously appreciated. Further analyses and generation of large scale and individual results will be needed to clarify whether the deadenylation-dependent mRNA degradation mechanism is still a valid model for “general” degradation of mRNA in *S. cerevisiae*.

We found that the impact of Lsm1 depletion on mRNA levels was correlated with transcript, and mainly coding sequence length (**Fig. 6G**) and identified association with translation inhibitors, such as Eap1, as inversely correlated with the obtained results (**Supplemental Fig. S9**). Translation initiation rates are lower for longer transcripts in yeast (Weinberg *et al*, 2016) and longer transcripts are generally more unstable (Neymotin *et al*, 2016). Thus, Lsm1 could be required for stabilizing long, less translated transcripts and, on the contrary, have a destabilizing effect on shorter, more frequently translated ones. Interestingly, the features of the transcripts that had lower levels following Lsm1 depletion are close to the ones that have been described for P-body RNA components in mammalian cells (Courel *et al*, 2019; Hubstenberger *et al*, 2017). Specifically, these studies indicated that longer RNA molecules with a lower level of GC3 content in the coding sequence (thus more AU-rich) are more likely to be present in condensates. Longer RNA can engage in multivalent interactions with multiple “glue” proteins to favor condensation (Kim & Myong, 2016). Among the proteins involved in condensate formation, a prominent role might be played by Pat1 (Pdc2 in *S. pombe*), which can induce phase separation in the presence of Dcp1, Dcp2 and RNA (Lobel & Gross, 2020). Thus, Lsm1-7 could be involved in maintaining translationally repressed transcripts in phase-separated condensates. In its absence, such condensates would be dissolved and the involved mRNA destabilized (**Fig. 7D, E**). Support for this hypothesis comes from the observation that, in neurons, Lsm1 interacts with translationally repressed mRNA (di Penta *et al*, 2009). In yeast, the partner of Lsm1-7, Pat1, does not sediment with polysomes under exponential growth conditions and is thus not present on translating ribosomes (Drummond *et al*, 2011). Pat1 contributes to the formation of P-body condensates in yeast (Sachdev *et al*, 2019; Pilkington & Parker, 2008) and its levels are are drastically reduced in the absence of Lsm1 (Bonnerot *et al*, 2000). Both Lsm1 and Pat1, are major components of P-bodies (Xing *et al*, 2020). Thus, it is possible that a fraction of translationally silent transcripts are maintained by Lsm1-7/Pat1 in a state that protects long mRNA from degradation. When Lsm1 is depleted, Pat1 levels decrease leads to lower level of condensates, exposing long mRNA to degradation. Shorter mRNA would be less likely to enter condensates, and would does be insensitive to P-body level variation. However, they could be stabilized under Lsm1 depletion if longer mRNA titrate degradation factors. This model may seem incompatible with the recent observation that the absence of Pat1 leads to accumulation of short poly(A) tail mRNA (Labeauvie *et al*, 2026). However, even in this case, short poly(A) tails could be the consequence of RNA stabilisation and not the cause of RNA degradation. Moreover, the lack of correlation between RNA half-life and Pat1 effects, suggest that deadenylation speed cannot be the limiting step in RNA degradation as proposed by the classical deadenylation-dependent mRNA degradation model. An additional problem with effects observed in slow growing mutants is that metabolism changes can affect RNA degradation. This could explain the apparent contradicting observation that deadenylation mutants affecting the Ccr4-NOT complex might modify RNA levels even without changes in poly(A) tail length (Tudek *et al*, 2026).

In addition to condensate formation, Lsm1-7 could also have transcript-specific effects, in particular for mRNA whose levels increased or decreased in strains defective for Lsm1 function, such as *RTC3*, *MBF1* or *XRN1*. The proteins coded by these transcripts were demonstrated or are predicted to be involved in RNA-related functions, such as detection of ribosome collisions for MBF1 (Kim *et al*, 2024). Determining whether Lsm1-7/Pat1 exhibits transcript-specific binding would be crucial for understanding its role in mRNA degradation or stabilization of such potential targets. Our previous attempts to purify Lsm1-TAP-associated transcripts yielded RNA populations similar to control purifications (Audebert *et al*, 2024), potentially due to either C-terminal tag interference or inherently low RNA affinity. Somewhat similar results were obtained previously when looking at the RNA populations co-purified with Lsm1 or Pat1 (Kershaw *et al*, 2023). In both purified fractions, clustering of the results indicated that the population of RNA enriched with Lsm1 and Pat1 resembled the one associated with Eap1, Caf20 and eIF4A and was different from the transcripts enriched with Pab1 or cap binding proteins eIF4G1/G2 or eIF4E. RNAs found enriched with Lsm1 and Pat1 were longer than average and displayed shorter half-lives than the global population. However, a transcript such as RTC3, stabilized in the absence of *LSM1* (He *et al*, 2018) and affected by Lsm1 and Dcp2 depletion (**Supplemental Fig. S3A**) was not among the RNA enriched in the co-purification data (Kershaw *et al*, 2023). This suggests that Lsm1-7/Pat1-RNA interactions may be either transient or weak. To detect such interactions, we reanalyzed published UV cross-linking data where Lsm1 and Pat1 were covalently linked to RNA prior to denaturing purification and RNA sequencing (Mitchell *et al*, 2013). While for many transcripts of interest the signal was very low, an RNA signal for Lsm1 can be observed towards the end of the *HXK1* transcript, which is stabilized by *PAT1*, *LSM1* and *DHH1* deletion (He *et al*, 2018) and had increased levels following Dcp2 depletion (**Supplemental Fig. S5**). When zooming in on the signal peak situated at the 3’ end of the transcript, we observed that the signal was centered on a succession of 8 uridines both for Lsm1 and Pat1, while it was absent from that region for Dhh1 (**Supplemental Fig. S10**). Thus, it is possible that part of Lsm1 effects are not due to a binding to oligoadenylated mRNA, but rather to U-rich or A-rich internal sequences towards the 3’ end of target mRNAs. Such specificity is reminiscent of the binding of Lsm2-8 to the U-rich, “UUCGUUUU” sequence at the 3’ end of U6 snRNA (Zhou *et al*, 2014a). It also correlated with the observation that *LSM1* deletion in *S. pombe* leads to an increase in the levels of RNA that contain several U residues at the 3’ end of the poly(A) tail (Grochowski *et al*, 2024). In mouse, Lsm1 was found to bind the AU-rich sequence of non-coding transcripts arising from pericentromeric chromatin (Zhu *et al*, 2023). Additional factors, such as RNA structure or specific sequences may also contribute to binding specificity, as demonstrated for plant Brome mosaic virus RNA in yeast (Jungfleisch *et al*, 2015). Further evaluation of the specificity of Lsm1-7/Pat1 binding to natural RNA substrates seem to be required to fully elucidate its role in mRNA degradation or translation.

In light of recent publications and our current findings, the molecular mechanisms by which Lsm1-7/Pat1 influences mRNA degradation and decapping remain unresolved. Our results are compatible with multiple potential scenarios involving translationally silent or activated mRNA and movement in or out condensates linked with protection from RNA degradation or activation of it. More work is needed to uncover and clarify the biochemical mechanisms that activate decapping on rapidly degraded transcripts, whether with support from deadenylation or not.

## Materials and Methods

### Yeast strains

Yeast strains and oligonucleotides are listed in **Supplemental Table S4**. We used BY4741 (Brachmann *et al*, 1998) as the basis for built strains. To obtain the *lsm1*-ideg strain (LMA5810) we used the same method as for the obtention of the *dcp2*-ideg strain (LMA5575) (Audebert *et al*, 2024). Briefly, we obtained a strain that expresses the *O. sativa* TIR1 gene under the control of an artificial promoter recognized by the Z_3_EV chimeric transcription factor (Ohira *et al*, 2017; McIsaac *et al*, 2014) and also contains a miniAID-tagged *LSM1*. This strain allows the induction of TIR1 expression by addition of β-estradiol to the culture medium. To obtain it, the MATα LMA5396 was transformed with a PCR product obtained with oligonucleotides CS1476 and CS1477 on template p1451 to add a FLAGX3-miniAID tag at the C-terminus of Lsm1. The obtained clones were tested by PCR on genomic DNA using oligonucleotides CS1640 and CS1478. Positive clones were further tested by immunoblotting with anti-FLAG antibodies to identify the correct insertion of the degron cassette. The obtained intermediate strain LMA5798 was crossed with LMA5419 and, following sporulation, clones that had both G418 resistance and the TRP1 marker were selected. The obtained strains were further validated by growth speed estimation on culture media with or without 100 μM IAA and 1 μM β-estradiol.

### Protein extraction and immunoblotting

For rapid tests of protein tagging, we used the extraction of proteins in SDS-containing buffer following a brief alkaline treatment (Kushnirov, 2000). Protein extracts were separated by electrophoresis on precast NuPAGE Novex 4-12% Bis-Tris gels and transferred by semi-dry blotting on reinforced nitrocellulose membranes (Bio-Rad). Ponceau Red staining was followed by incubation for 30 minutes in PBS buffer containing 0.1% Tween-20 and skimmed milk as blocking reagents. Incubation with anti-FLAG antibodies (A8592, Sigma, anti-FLAG M2) at 1/2000 dilution in PBS/Tween for 1 hour was followed by successive washes and chemiluminiscence revelation of the signal (Clarity, Bio-Rad). For tests of degron induction effect we used fresh cultures of exponentially growing yeast cells in YPD medium (absorbance at 600 nm of about 1) to which IAA and β-estradiol were added for different incubation times. Then, yeast cells were recovered by centrifugation and processed for immunblotting.

### RNA extraction and preparation for sequencing and RT-qPCR

Samples for sequencing and RT-qPCR were prepared by independent cell cultures at different dates in 50 ml volumes of YPD with or without addition of IAA and β-estradiol. RNA was extracted with the hot phenol-chloroform method (Collart & Oliviero, 2001) followed by two additional acid phenol-chloroform-isoamylic acid extractions and precipitation in presence of ammonium acetate and ethanol. The precipitate was recovered in water by incubating 10 minutes at 65°C and quantified by A260nm absorbance. Ten μg of total RNA were treated with Turbo DNase (Ambion). One microgram of DNase treated RNA served for strand specific reverse transcription with SuperScript III. Oligonucleotide pairs used for qPCR (SsoAdvanced Universal SYBR Green Supermix, Bio-Rad) are listed in **Supplemental Table S4**. For RNA sequencing, 2 μg of total RNA were ribodepleted with riboPOOLs specific for *S. cerevisiae* (siTOOLs Biotech) following manufacturer recommendations. Ribodepleted samples were precipitated in the presence of sodium acetate, ethanol and linear poly-acrylamide as carrier. RNAs were solubilised in 19.5 ul of Fragment, Prime and Finish mix of the TruSeq Stranded RNA sequencing kit (Illumina). Next, the manufacturer instructions were used to obtain DNA libraries that where sequenced by Novogene.

### Metabolic labeling and complexes purification

Heavy lysine (L-Lysine-^13^C_6_,^15^N_2_, noted K_8_) was used for pulse labeling of cultures for strain Dcp1-TAP (LMA4264) and Lsm1-TAP (LMA4985) from the systematic TAP tag collection (Ghaemmaghami *et al*, 2003). Two liters of culture in synthetic complete medium containing unlabeled lysine (K_0_) were grown to an absorbance of 1.5, briefly centrifuged to collect the cells, and transferred to 500 ml of 30°C medium containing 50 mg/L K_8._ Following incubation under agitation at 30°C, cells were briefly centrifuged at 4°C and the pellet was frozen at −80°C until use. For purification of protein complexes we used a previously described protocol (Namane & Saveanu, 2022). Briefly, a cell extract was obtained by FastPrep vortexing of cells in the presence of glass beads in a buffer containing 20 mM HEPES K, 100 mM potassium acetate, 5 mM MgCl_2_ and protease inhibitors. A fraction of the extract was analyzed as the input sample and the rest was incubated with home-prepared IgG-Dynabeads in the presence of additional 0.5% Triton X100. Following an incubation of 2 hours at 4°C, the beads were washed and the complexes eluted by incubation successively with 2M MgCl_2_, 4M MgCl_2_ and SDS 2% in Tris EDTA buffer. The high salt eluates were combined and proteins were precipitated by addition of 50 μg sodium deoxycholate and a thrichloro-acetic acid for immunoblotting. A fraction of the eluate was precipitated by methanol chloroform (Wessel & Flügge, 1984) and further processed for mass spectrometry.

### Mass spectrometry analysis of total and purified samples

Briefly, enzymatic digestion of protein extracts, peptide washing and LC-MS/MS were performed as described (Namane & Saveanu, 2022). Protein samples diluted in a 8M urea buffer were reduced with TCEP and modified with iodoacetamide (IAA). Lys-C and trypsin digestion of proteins was followed by desalting of peptides in OMIX C18 100 μl tips. Elution in acetonitrile/TFA solution was followed by SpeedVac removal of the solvent. Just before mass spectrometry, peptides were dissolved in a water/acetonitrile/TFA mix (96/4/0.1 ratios). Liquid chromatography used an EASY-nLC 1000 capillary column and a linear gradient of 2 hours was used for each run. Acquisition of spectra was done on an LTQ-Orbitrap Velos (Thermo) in a data-dependent mode, with MS/MS scans for the 20 most abundant peaks. Following data acquisition, the processing of RAW files was done with MaxQuant with default parameters and using a yeast (*S. cerevisiae*) proteome database. The presence of heavy and light lysine in the peptides and the relative signal intensities of the signal were used for peptide and protein quantification.

### Data analysis and statistics

Mass spectrometry results processed with MaxQuant (Cox & Mann, 2008) were analyzed using R. Total protein intensities, as reported by MaxQuant in log_10_ transformed values were normalized based on the median of each sample (6 total protein samples and 3 replicates for Lsm1-TAP and Dcp1-TAP purifications). Then, proteins of interest were selected based on enrichment computed over total extracts, if the information was available, or over an estimate of protein abundance from published data. Normalized and selected results are provided in **Supplemental Table S1** for Lsm1-TAP and Dcp1-TAP. For peptides containing lysines, an evaluation of the heavy amino acid labeling status was done in a separate analysis using MaxQuant. The heavy to light ratio for protein groups obtained with MaxQuant, HL, was transformed to percentage of labeling using the formula “labeling % = HL/(1+HL)*100”. For each sample, the median of labeling for all the quantified proteins was computed and substracted from each individual protein value for normalization (**Supplemental Table S2**). Proteins of interest were selected for visualization using *ggplot2* and *tidyplots* (Engler, 2025) R packages. **RNA sequencing results** were obtained as compressed *fastq* files from Novogene. The reads were mapped to the yeast genome using STAR (Dobin *et al*, 2013) with default parameters, except the *alignIntronMax* (1500), *alignMatesGapMax* (1500) and *alignSJoverhangMin* (5). The *featureCounts* function of the subRead program (Liao *et al*, 2014) was used for counting read numbers for different features. Reads corresponding to ribosomal RNA were removed from the count table and signal was normalized and assessed for differences between samples using the *voom* method of the *limma* R package (Law *et al*, 2014). RNA signal genome coverage results were visualized with IGV (Robinson *et al*, 2011). The Welch adaptation of the *t*-test as implemented in R (R Core Team, 2024) was used for most comparison of values obtained in replicate experiments (peptides labeling, qPCR and RNASeq for individual transcripts). Comparison of populations of transcripts for global changes was done using the Wilcoxon signed-rank test.

## Data deposition

Mass spectrometry raw and processed data are available in the PRIDE repository with the accession number PXD062107. RNA sequencing results have been deposited in GEO, accession number GSE349672.

## Supplemental material

Supplemental material consists of 10 supplemental figures (**S1** to **S10**) and four data tables (**Suppl. Table S1** to **S4**).

## Acknowledgments

We thank Lucia Oreus for media preparation and Alain Jacquier, Gwenael Badis, Micheline Fromont and our former colleagues of the GIM laboratory for helpful discussions and support and Sara Luisa Pinto de Carvalho for manuscript comments. We thank Elodie Turc, Laure Lemée and Chloé Baum from the BIOMICS platform, Institut Pasteur, for performing an initial set of RNASeq experiments. We thank Mariette Matondo and Julia Chamot-Rooke for providing access to the mass spectrometry facility of the Pasteur Institute.

## Funding

This work was funded by the French national agency ANR through the project ANR-18-CE11-0003 (DefineNMD).

## Supplemental material

**Supplemental Figure S1.**
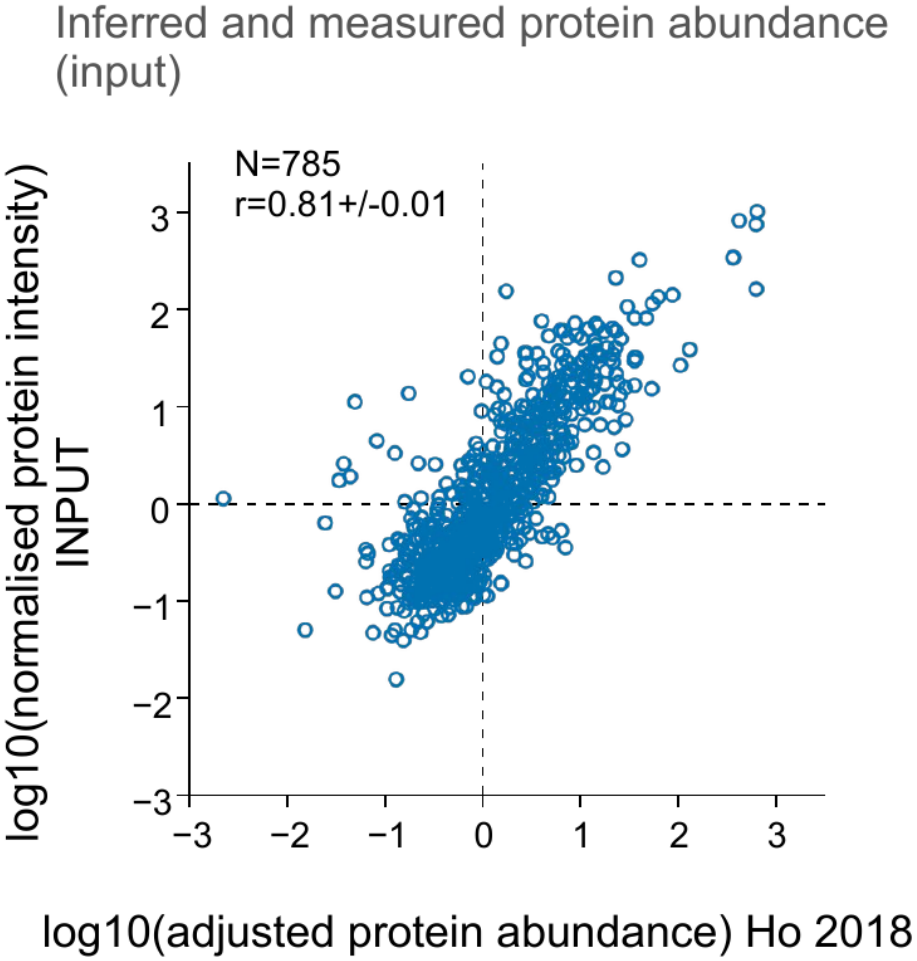
Correlation between normalized protein intensity and abundance. Data for protein abundance were extracted from (Ho et al, 2018). The obtained linear regression equation was used to infer pseudo-intensity values for all proteins, allowing enrichment calculations.

**Supplemental Figure S2.**
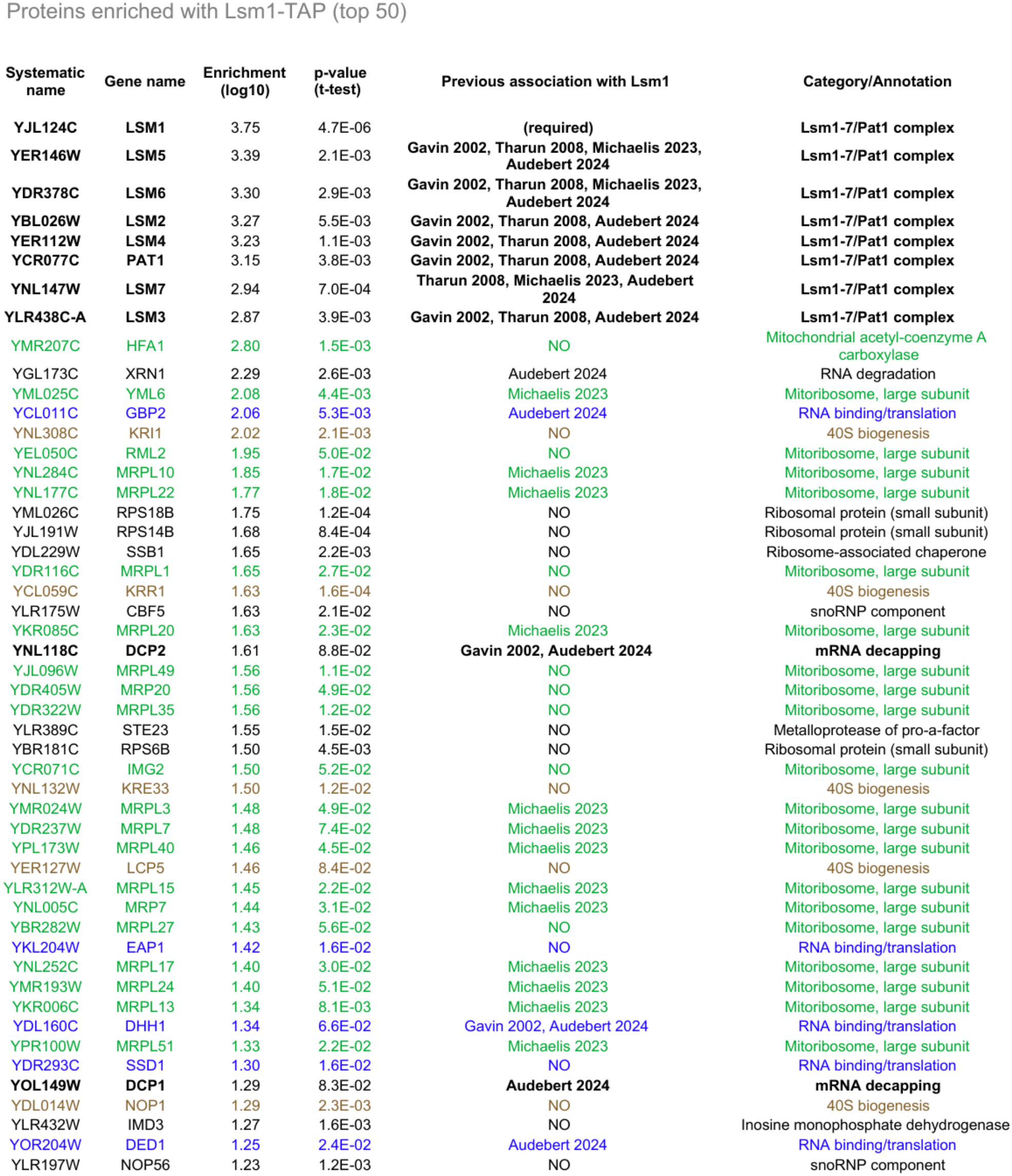
List of top 50 proteins enriched in association with Lsm1-TAP. Colors indicate groups of related proteins, in green components of the large subunit of the mitoribosome, in blue, RNA binding proteins that are potentially present in the same RNPs as Lsm1 and in brown, proteins involved in 40S ribosomal subunit biogenesis. Previously described associations, extracted from the BioGrid database are indicated.

**Supplemental Figure S3.**
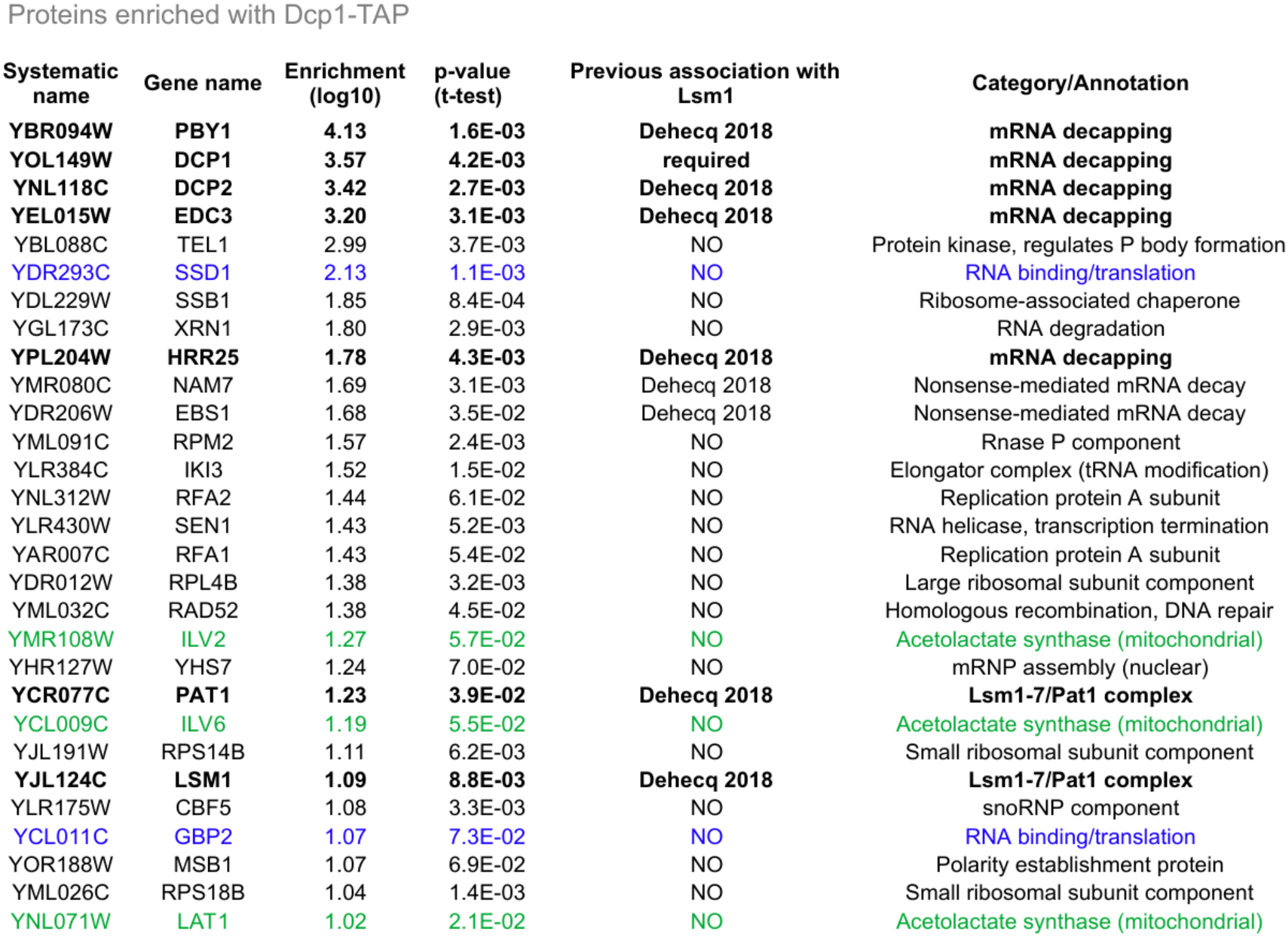
List of proteins enriched by a factor of at least 10 in association with Dcp1-TAP. Colors indicate groups of related proteins, in green mitochondrial proteins and in blue, RNA binding proteins that are potentially present in the same RNPs as Dcp1.

**Supplemental Figure S4.**
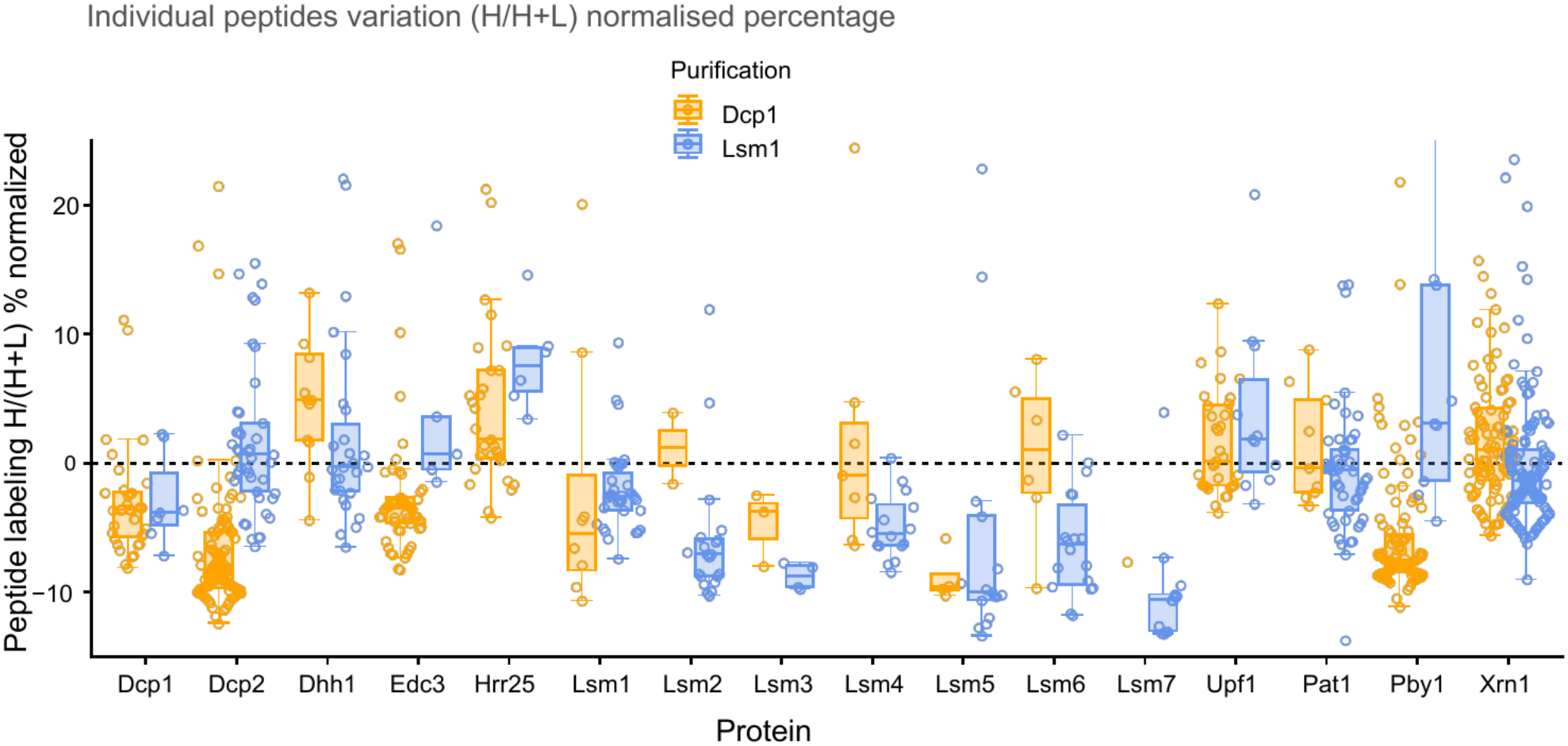
Variability of the heavy lysine labeling for individual peptides of selected proteins. Relative difference in labeling normalized to each sample is indicated on the vertical axis for peptides of different co-purified proteins. A “zero” value corresponds to average labeling in the sample.

**Supplemental Figure S5.**
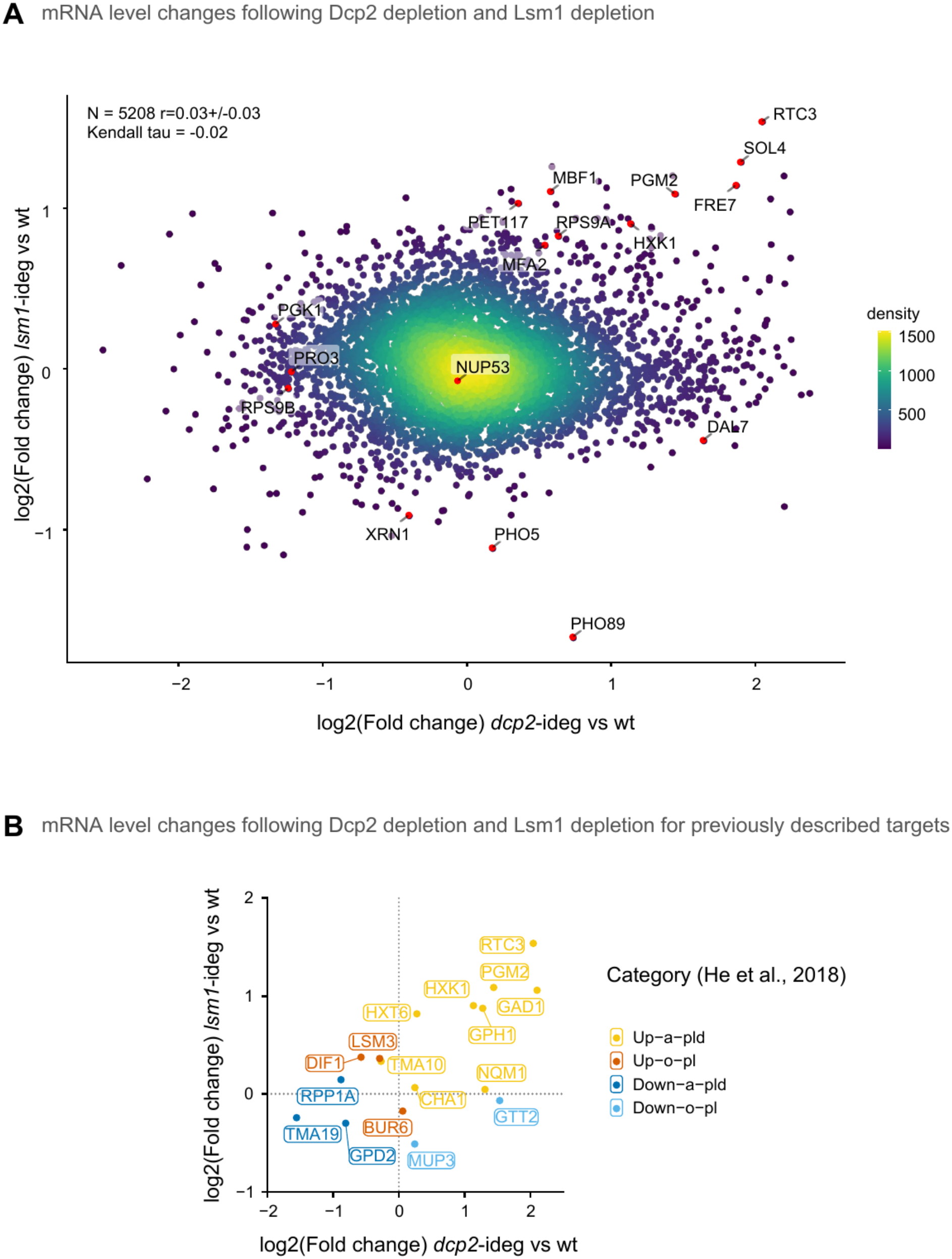
Correlation between transcript level changes in *lsm1*-ideg and *dcp2*-ideg strains and previously published result using LSM1 and DCP2 deletion strains (He et al, 2018). **A.** Lack of correlation between transcript level changes following Lsm1 and Dcp2 depletion. Labeled transcripts correspond to genes that were analyzed by RT-qPCR **B.** Results for transcripts that were individually validated in the He et al., 2018 paper as affected by *LSM1* or *DCP2* deletion were extracted from our RNA seq data and represented in a scatter plot. The category of each transcript, according to He et al., is written on the right of the panel (*Up-o-pl* - upregulated only in lsm1 and pat1 deletion mutants, *Up-a-pld* - upregulated in *pat1*, *lsm1* and *dcp2* deletion mutants, *Down-o-pl*, downregulated in *pat1* and *lsm1* deletion strains and *Down-a-pld*, downregulated in *pat1*, *lsm1* and *dcp2* deletion strains.

**Supplemental Figure S6.**
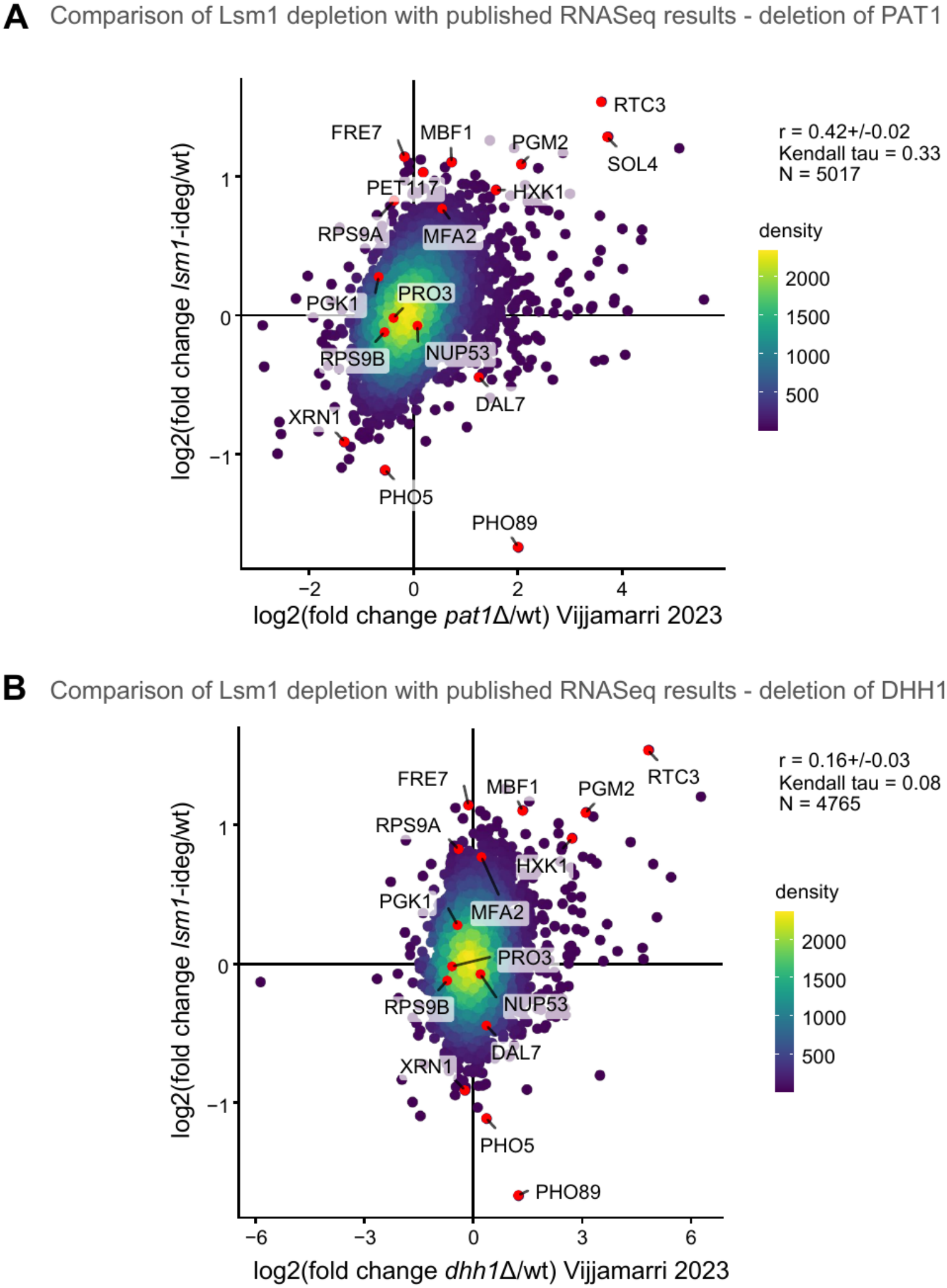
Comparison with published results. Changes in transcripts following Lsm1 depletion are globally correlated with the impact of *pat1* deletion (**A**) but were only weakly correlated with *dhh1* deletion results (**B**) (Vijjamarri et al, 2023).

**Supplemental Figure S7.**
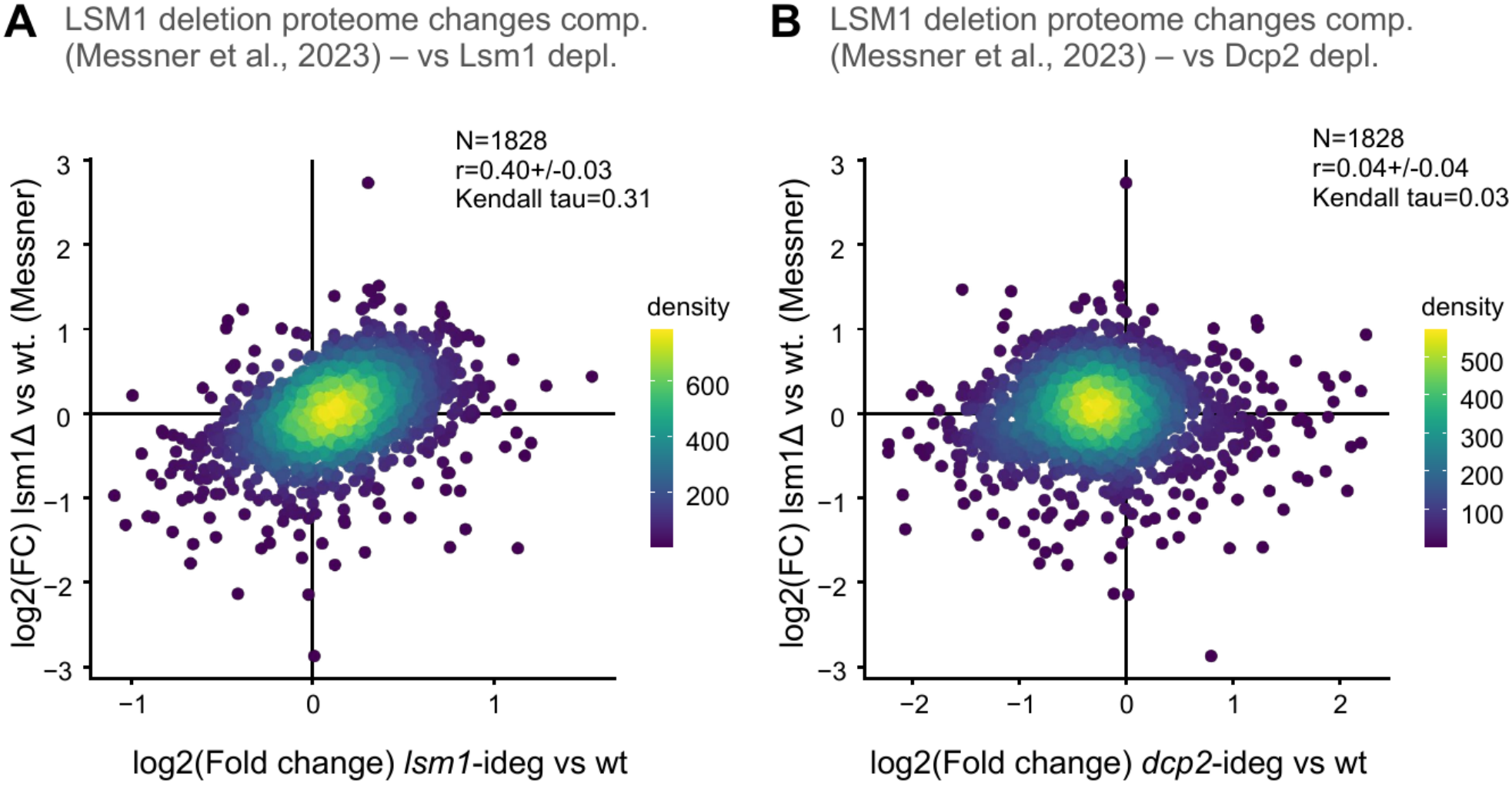
Correlations between mRNA and proteome changes. **A.** The levels of mRNA changes following Lsm1 depletion were compared with the reported changes in protein levels in an *lsm1* deletion strain (Messner et al, 2023). **B.** Similar comparison for the changes in RNA levels following Dcp2 depletion and lsm1 deletion. The indicated coefficients correspond to Pearson and Kendall correlation test values.

**Supplemental Figure S8.**
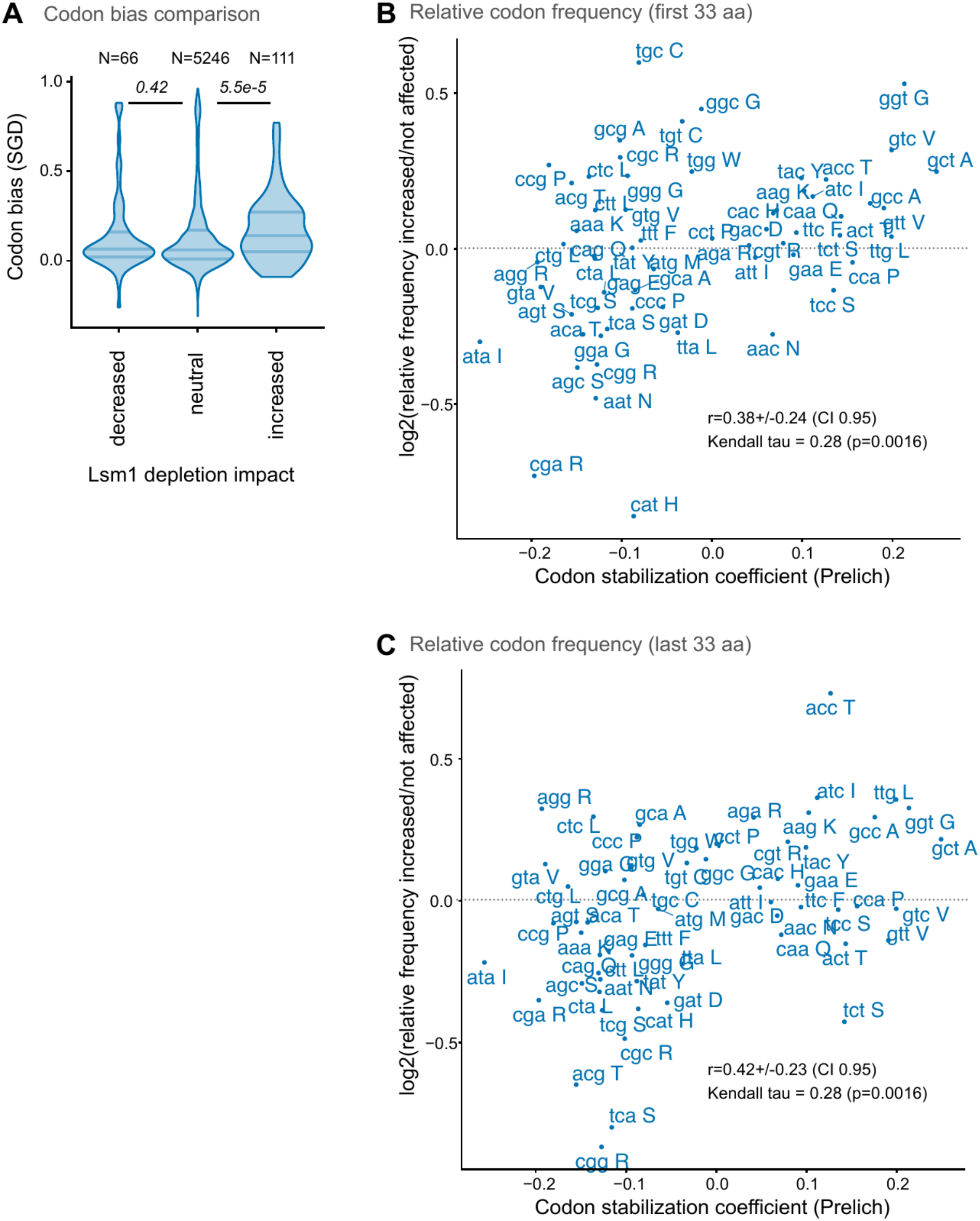
Codon bias and codon frequency among transcripts affected by Lsm1 depletion. **A.** Codon bias, as extracted from SGD, was compared among three different classes of transcripts, decreased, neutral or increased. Comparison p-values values correspond to Kolmogorov-Smirnov tests. **B.** Relative frequency of codon usage in the first 33 codons of increased level transcripts compared with neutral ones represented along the corresponding codon stabilization coefficient (Presnyak et al, 2015). Pearson and Kendall correlation coefficients are indicated. **C.** Similar to B, but for the last 33 codons upstream stop.

**Supplemental Figure S9.**
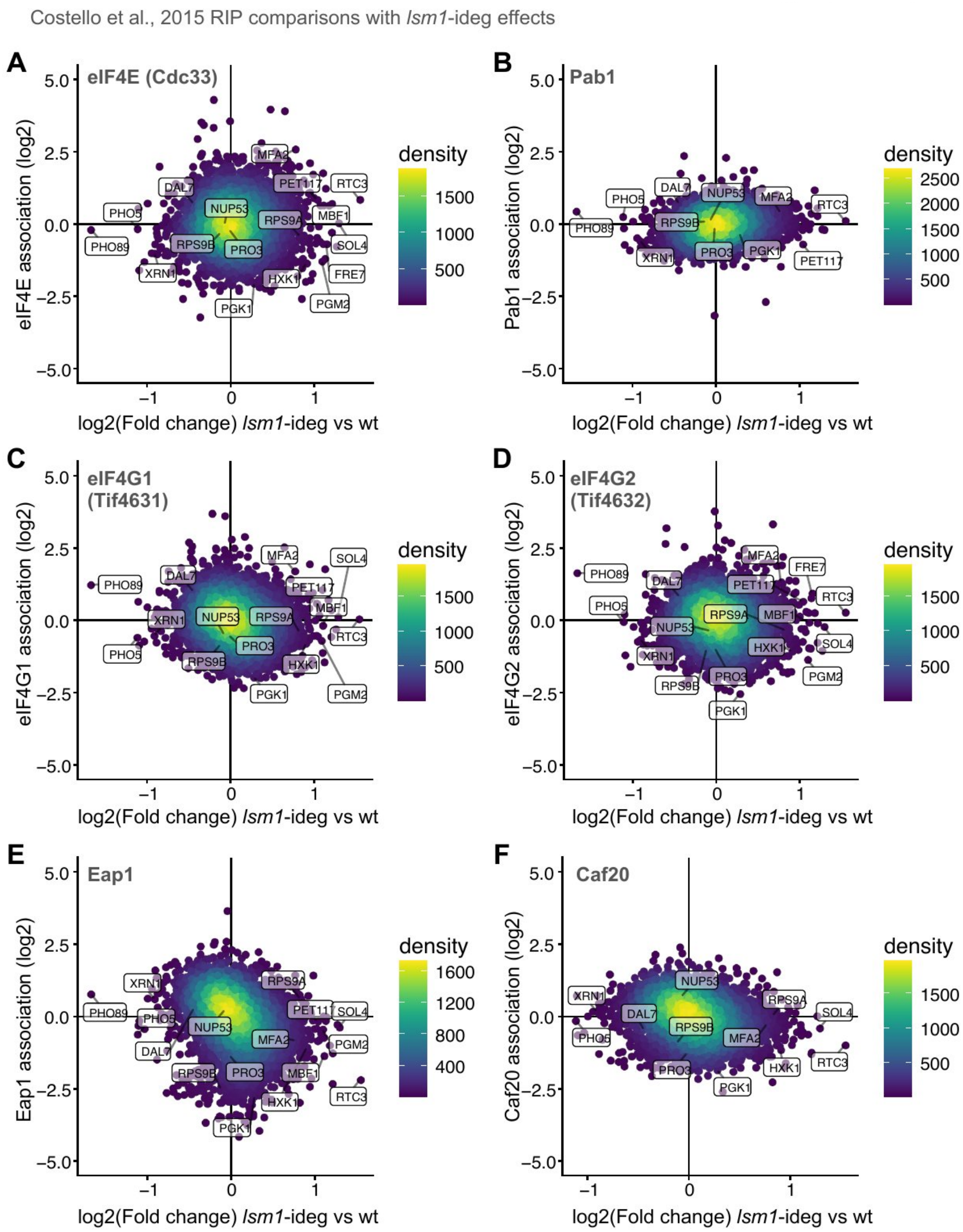
Comparison of Lsm1 depletion effects and previously reported RNA association with translation factors. Relative association of mRNA with proteins that bind to the cap or cap-binding proteins (Costello et al, 2015) were compared with the impact of Lsm1 depletion. In each case, transcripts that were individually tested in this work are labeled.

**Supplemental Figure S10.**
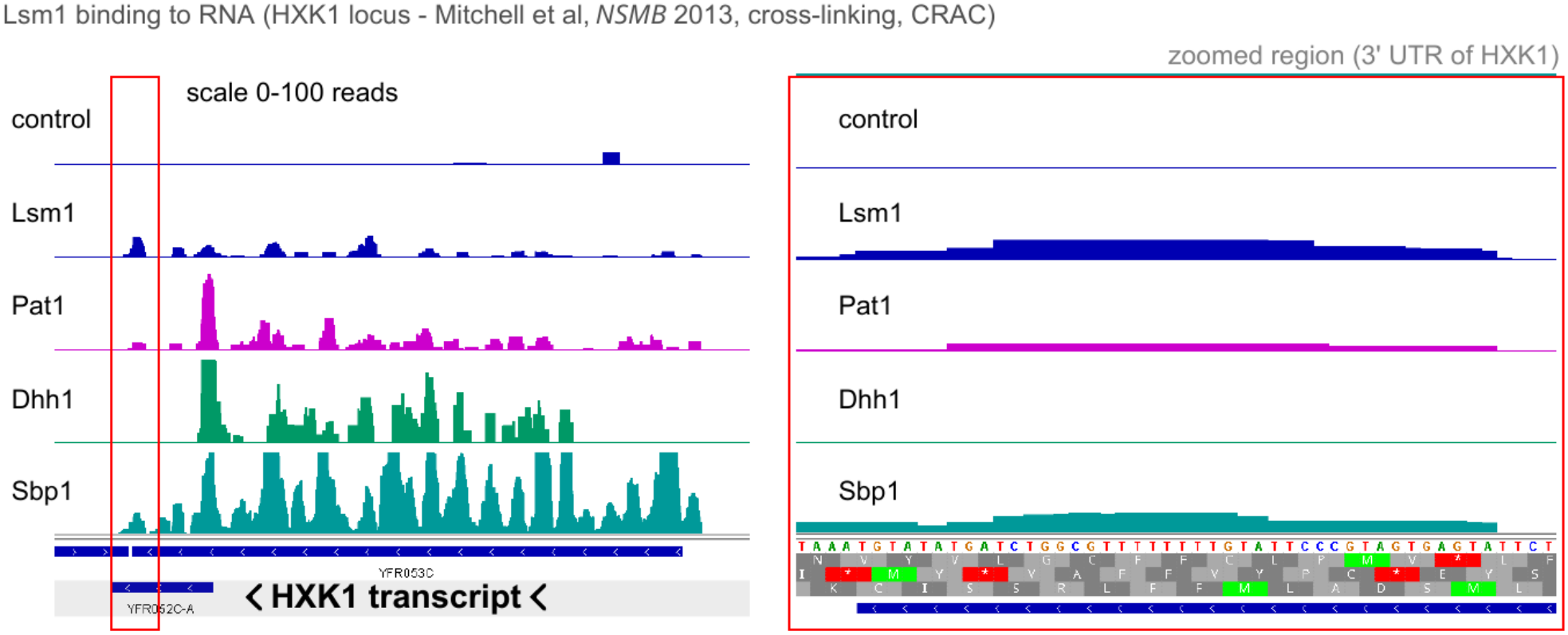
Lsm1-7/Pat1 binding to a Dcp2-sensitive transcript. RNA sequencing results from the protein-mRNA crosslink article by (Mitchell et al, 2013) (GEO GSE46142) were mapped to the yeast genome and visualized with the Integrative Genome Viewer (IGV) at the HXK1 locus. A region with signal in the 3’ UTR of HXK1, specific for Lsm1 and Pat1, is shown in more detail, together with the DNA strand sequence.

## Notes

### Competing Interest Statement

The authors have declared no competing interest.

